# Decoding emerging microbial lipids and proteins in diet-gut-liver crosstalk

**DOI:** 10.64898/2026.11.27.769623

**Authors:** Ifrat Tamanna, Helena Mannochio-Russo, Abhijit Paul, Abdul Qadeer, Mirva Pääkkönen, Anna Aatsinki, Xiaorui Zhao, Axel Kornerup Hansen, Dennis Sandris Nielsen, Pieter C. Dorrestein, Otto Kauko, Hanne Christine Bertram, Santosh Lamichhane

## Abstract

The gut microbiome transforms dietary substrates into a chemically diverse repertoire of metabolites that influence host physiology, yet the dietary determinants of microbial lipid metabolism remain poorly understood. Here, we investigated how dairy fermentation and dietary fiber shape microbial metabolism and gut-liver interactions during a six-week controlled dietary intervention in 36 growing male rats fed milk or yogurt, with or without 5% inulin. By integrating targeted bile acid analysis, untargeted tandem mass spectrometry and plasma nuclear magnetic resonance metabolomics, proteomics and gut microbiome profiling, we characterized diet-associated metabolic changes across intestinal, hepatic and circulating compartments. Inulin was the principal driver of intestinal bile acid remodeling, reducing several secondary bile acids while increasing selected primary bile acids, whereas the fermented dairy matrix further modified bile acid profiles, particularly in the liver. Untargeted metabolomics combined with feature-based molecular networking revealed extensive diet-responsive bile acid-related and lipid-like features, including previously uncharacterized conjugated species and amino acid-containing lipid conjugates, highlighting the chemical diversity of the gut metabolome. These metabolic shifts were accompanied by alterations in intestinal and hepatic protein signatures involved in lipid, cholesterol and bile acid metabolism and epithelial function. Multi-omics factor analysis further identified coordinated variation among bile acids, microbial taxa, metabolites and host proteins, linking intestinal molecular signatures to gut pH. Together, these findings show that inulin and dairy fermentation differentially shape the intestinal bile acid and lipid landscape and suggest coordinated molecular responses across the gut-liver axis. This work expands the repertoire of diet-responsive microbial metabolites and provides a foundation for investigating their contribution to host metabolic physiology.

## Introduction

Diet rapidly and reproducibly reshapes gut microbial ecology and metabolic function. Macronutrients and dietary fibres that escape digestion and absorption in the upper gastrointestinal tract become the primary substrates for gut microbes, with downstream consequences for colonic pH, metabolite composition and intestinal homeostasis^1,2^. Complex fermentable carbohydrates such as inulin lower gut pH and promote a microbiome with high saccharolytic potential^3,4^, whereas protein- or lipid-rich substrates shift microbial metabolism towards proteolytic pathways and distinct metabolite profiles. These include higher concentrations of amino acid fermentation products, and clusters of putrefactive microbes correlate positively with short-chain fatty acids (SCFAs)^1^. Fermented dairy matrices add further complexity and may modulate host-microbe interactions differently from their non-fermented counterparts, for example through their lipid fraction^5,6^. A central mechanism through which gut microbial activity affects host physiology is the production and biotransformation of metabolites, including SCFAs, amino acid-derived molecules and structurally diverse compounds such as bile acids and other lipids^7–9^. These diet-responsive microbial metabolites shape the physicochemical environment of the gut, including luminal pH, which can influence intestinal barrier function and signalling to peripheral organs^10^.

The gut-liver axis is one of the most important metabolic links between the intestine and the rest of the body^11^. The hepatic portal vein delivers microbially produced and modified metabolites directly from the intestine to the liver, establishing a continuous biochemical dialogue between the two organs. Bile acids are central to this microbe-host crosstalk. They are synthesised in the liver, secreted into the small intestine and, during enterohepatic circulation, extensively transformed by gut microbes into a diverse spectrum of secondary, conjugated and re-conjugated species that regulate lipid absorption, energy homeostasis and immune signalling^12–14^. Dysregulation of these processes has been implicated in metabolic disease^15^. Dietary inulin, for example, reshapes the murine gut microbiota and bile acid profile, notably increasing cholic acid, a ligand of bile acid receptors^16^. Recent advances in mass spectrometry and molecular networking have revealed an expanding landscape of microbial metabolites, including novel bile acid amidates, fatty acid conjugates such as N-acyl lipids (e.g. histamine-C3) and other conjugated signalling lipids^17–23^.

Despite increasing recognition of these emerging microbial molecules, the dietary and physiological factors that shape their production remain poorly understood. The interaction between dairy (fermented or non-fermented) and fermentable fibres is particularly relevant to this question, given their combined effects on microbial composition, fermentation activity, colonic pH and bile acid metabolism. Previous studies have shown that the dairy matrix and inulin interact, producing matrix-dependent shifts in gut fermentation and pH^24^ and in host gene expression^5^. However, whether this interaction extends to the production of the emerging classes of microbial bile acid conjugates and signalling lipids described above has not been examined. Multi-omics approaches provide an essential systems-level perspective for linking microbial metabolic outputs to host responses^25,26^. Using samples from the same animal study, we applied an integrative framework combining targeted bile acid mass spectrometry, untargeted tandem mass spectrometry (MS/MS)- and nuclear magnetic resonance (NMR)-based metabolomics, and proteomics. A single-pot extraction workflow^27^ enabled simultaneous recovery of metabolites, bile acids, lipids and proteins from the same colon content and liver samples. With this approach, we examined how milk versus yogurt intake, with or without inulin, modulates intestinal pH, microbial fermentation, bile acid transformation and the emergence of previously unrecognised microbial lipid species across the gut-liver axis.

## Results

We characterised the metabolome and proteome of colon content and liver samples from rats in the four dietary intervention groups. Our main aim was to investigate how the dairy matrix and inulin supplementation affect emerging microbial metabolites. In total, 31 colon content samples and 35 liver samples were analysed by untargeted LC-MS/MS metabolomics. The data were processed with feature-based molecular networking (FBMN), and metabolites were annotated using the GNPS2 spectral libraries, complemented by bile acid annotation based on known MS/MS fragmentation patterns. These datasets were integrated with untargeted proteomics, plasma NMR metabolomics, caecal microbiome data and physiological measurements using multi-omics factor analysis (MOFA).

### Untargeted metabolomics reveals diet-dependent changes in colonic content and liver lipid and lipid-like metabolites

To investigate diet-associated changes in microbial lipids and lipid-like metabolites in the rat colon, we analysed untargeted LC-MS/MS data from the four dietary groups using FBMN in GNPS2^28^. Of the detected MS/MS features, 770 were annotated using the GNPS2 spectral libraries. Differential abundance analysis identified 48 annotated lipid and lipid-like metabolites in colon content that were significantly altered in at least one dietary group relative to the milk group (Figure 2A; Supplementary Table 1; Supplementary Figure S1). Among these, an unconjugated tetrahydroxylated bile acid, an unsaturated ursodeoxycholic acid-related metabolite (trihydroxy BA-dihydroxy BA ester) and a dihydroxy bile acid were significantly decreased in both the milk + inulin and yogurt + inulin groups compared with the milk group, consistent with fibre-induced changes in microbial metabolism (Figure 2B). These metabolites were also lower in the yogurt group than in the milk group, suggesting that the fermented dairy matrix also influences their production in the rat colon. In contrast, a tetrahydroxylated bile acid (Δ mass 96.9833) and a sulfated dihydroxy bile acid were significantly increased in the milk + inulin group relative to the milk group. Fatty acid-containing conjugates were also significantly increased in the milk + inulin group relative to the milk group.

**Figure 1.**
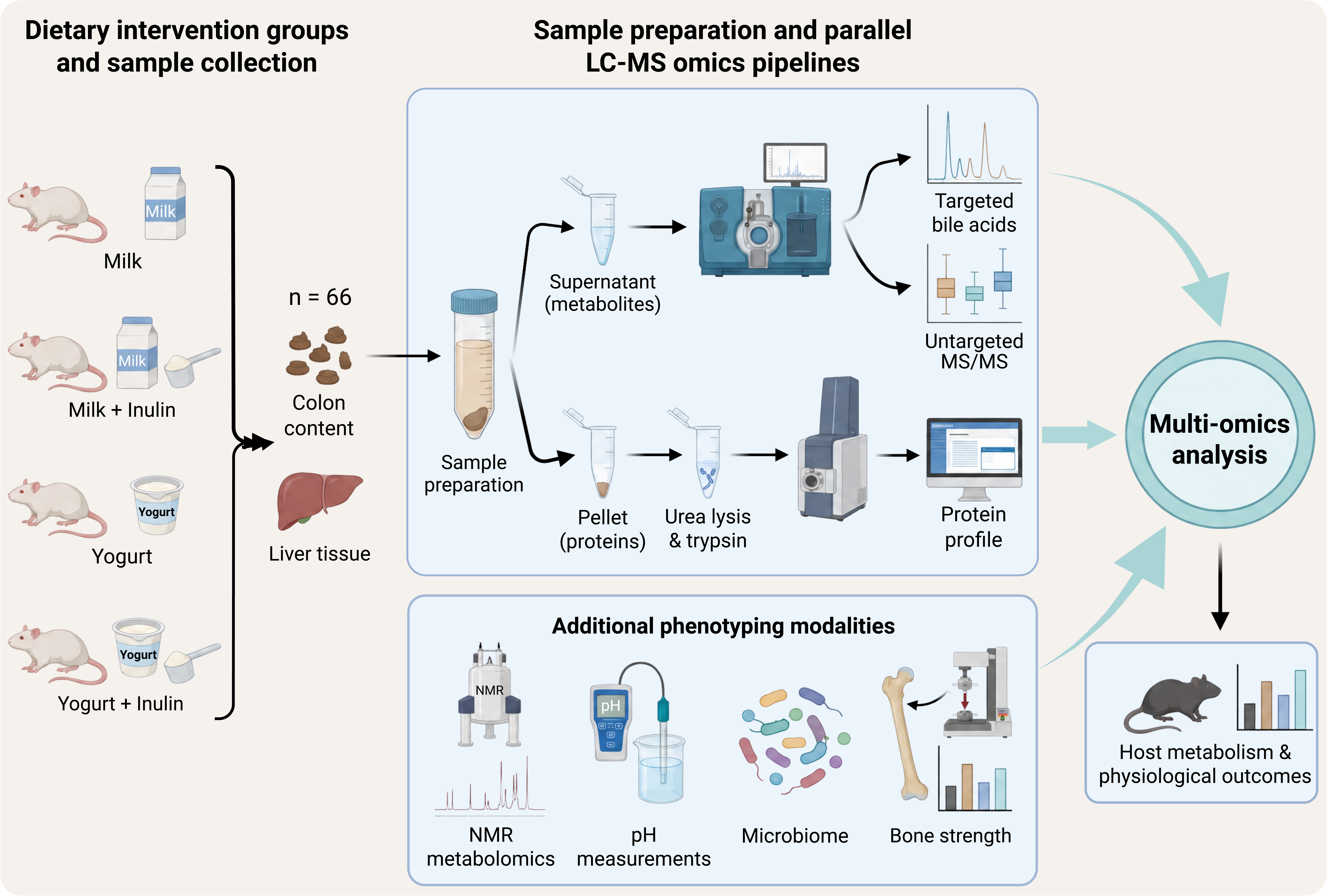
An overview of the study design and analytical workflow. A total of 66 samples from four dietary groups were collected from rats assigned to four dietary intervention groups that differed in dairy matrix and inulin supplementation. Samples were subjected to targeted bile acid and untargeted tandem mass spectrometry-based metabolomics using liquid chromatography coupled to mass spectrometry in the metabolomics pipeline, and urea-based cell lysis in the trypsinisation protein extraction method, followed by analysis on a trapped-ion mobility spectrometry-time-of-flight (TIMS-TOF) mass spectrometer in the proteomics pipeline. Metabolomics and proteomics data, together with NMR metabolomics data, pH measurements, microbiome data and bone strength parameters, were integrated into a multi-omics analysis using MOFA. This approach was used to investigate relationships among dietary interventions, the effect of dietary fibre, gut microbial activity, host metabolism and physiological outcomes.

**Figure 2.**
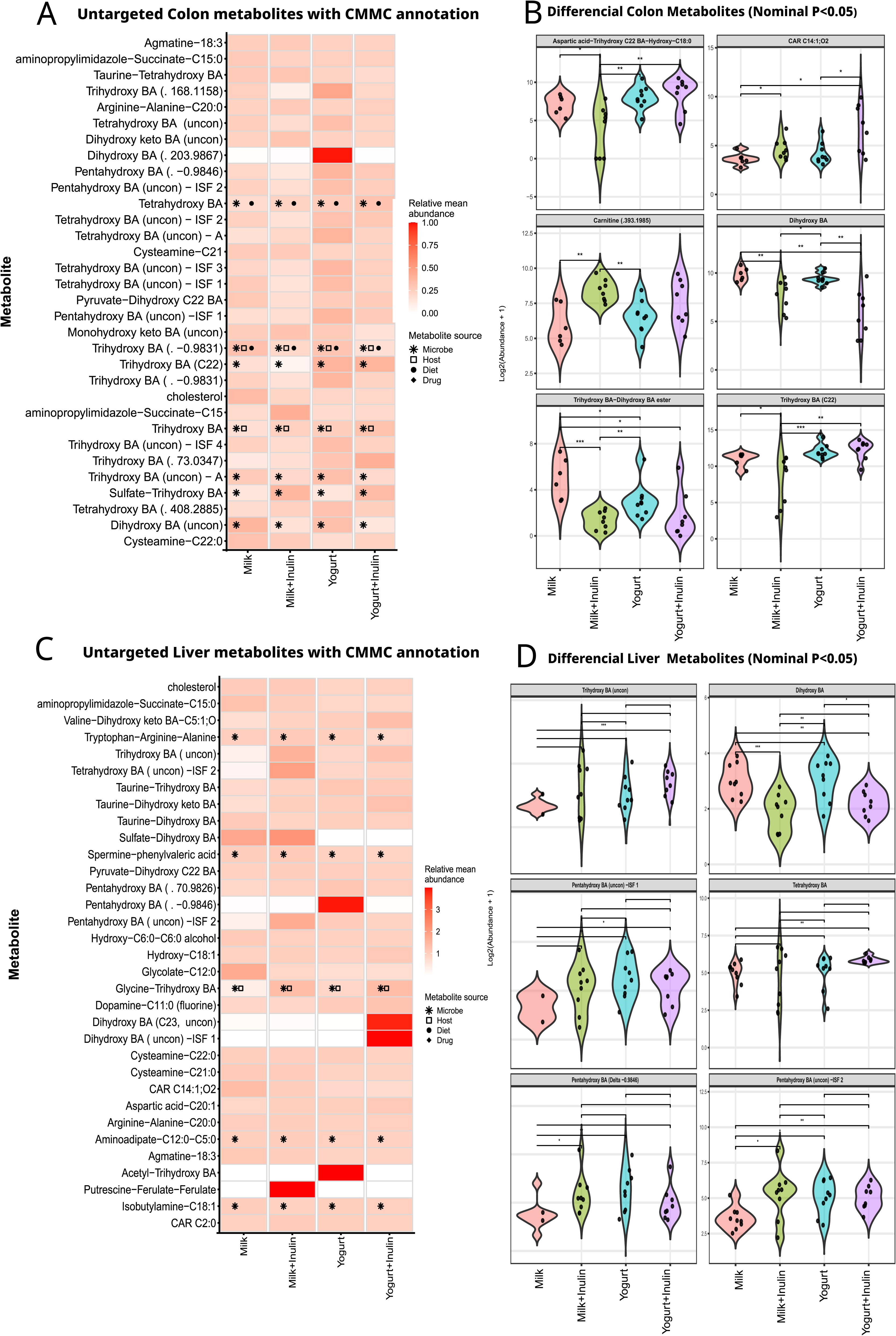
Effects of milk and yogurt, with or without inulin, on the colon content and liver metabolomes. (A, C) Heatmaps of the top 30 metabolites, ranked by mean log2 abundance, across the four groups (milk, milk + inulin, yogurt and yogurt + inulin) in colon content (A; with microbial metabolite annotation from CMMC) and liver (C), showing the effects of the dairy matrix and dietary fibre on the colon content and liver lipidomes. Bile acid derivatives were among the predominant classes of annotated features. Colours show relative abundance (red, higher; white, lower). (B, D) Violin plots with overlaid box plots of significantly altered lipid and lipid-like metabolites in each dietary group relative to the milk group in colon content (B) and liver (D). Metabolite abundances were log2-transformed before analysis, and pairwise comparisons were performed with the Wilcoxon rank-sum test followed by Benjamini-Hochberg false discovery rate (FDR) correction (significance threshold: FDR < 0.05).

Liver extracts from the four dietary groups were analysed in the same way. Differential abundance analysis identified 46 annotated lipid and lipid-like metabolites in the liver that were significantly altered in at least one dietary group relative to the milk group (Figure 2C; Supplementary Table 2). Notably, a dihydroxy bile acid was significantly decreased in both the milk + inulin and yogurt + inulin groups compared with the milk group, whereas an unconjugated pentahydroxylated bile acid and a trihydroxy bile acid were significantly increased in both inulin groups, indicating an effect of inulin on these bile acids in the liver (Figure 2C, D; Supplementary Figure S2). In the yogurt group, the trihydroxy bile acid was decreased, and the unconjugated pentahydroxylated bile acid (alternatively, a monohydroxy bile acid with two keto groups) was increased relative to the milk group (Supplementary Table 2), indicating that fermentation of the dairy matrix may also modulate these liver metabolites. These results are consistent with diet-dependent shifts in microbial lipid metabolism that are reflected in the liver metabolite profile.

To complement these findings, we further sought to merge ion forms of the same molecule, using a two-factor model with dairy matrix, inulin and their interaction. Both inulin and the dairy matrix altered the colon content metabolome, without an interaction between them, whereas the liver responded mainly to the dairy matrix. We found that urobilinoids, the microbial reduction products of bilirubin, decreased with inulin in both colon content and liver, but only in milk-fed rats (matrix × inulin interaction P < 0.02 in both tissues), providing a matrix-dependent gut-liver signal. Next, soluble phosphate in colon content also increased with inulin and with yogurt, consistent with calcium phosphate dissolving in a more acidic colon. Furthermore, we also observed that inulin strongly increased the host-derived metabolites 1-methylnicotinamide and N1, N8-diacetylspermidine in colon content (30- to 50-fold; q < 0.001) and in the liver; while in the yogurt group S-adenosylhomocysteine were found to be increased (Supplementary Figures S3-S5).

### The dairy matrix and dietary fibre remodel bile acid profiles in colon content and liver

Untargeted LC-MS/MS analysis showed that numerous lipid-like metabolites, including newly identified conjugated bile acids, differed between the dietary groups. To characterise these changes further, we performed targeted bile acid profiling of colon content and liver samples. Using an in-house bile acid library, we quantified 33 bile acid species and compared their mean log2 abundances between the dietary groups. In colon content, the largest differences in bile acid composition were between the milk and milk + inulin groups, followed by the milk and yogurt + inulin groups, indicating that dietary inulin had a stronger effect on colonic bile acid metabolism than the dairy matrix alone (Figure 3A; Supplementary Table 3). Several secondary bile acids, including hyodeoxycholic acid (HDCA), glycoursodeoxycholic acid (GUDCA) and glycohyodeoxycholic acid (GHDCA), were significantly reduced in both the milk + inulin and yogurt + inulin groups relative to the milk group (FDR < 0.05), consistent with altered microbial bile acid metabolism. In contrast, the primary bile acids β-muricholic acid (βMCA) and cholic acid (CA) were significantly increased in the milk + inulin group, whereas glycodeoxycholic acid (GDCA), glycochenodeoxycholic acid (GCDCA) and ω-muricholic acid (ωMCA) did not differ between the groups (Figure 3C, Supplementary Figures S6). The liver showed a similar overall pattern, with the largest differences again between the milk and milk + inulin groups, followed by the milk and yogurt + inulin groups (Figure 3B; Supplementary Table 4). However, fewer bile acids changed significantly than in colon content, indicating a more modest hepatic response to the diets. Among the significantly altered bile acids, 7-oxo-HDCA, 7-oxo-DCA, tauro-ω-muricholic acid (TωMCA) and THCA increased with both inulin supplementation and the yogurt matrix (Figure 3D, Supplementary Figure S7), suggesting that both dietary fibre and fermentation influence hepatic bile acid composition. Together, these findings indicate that inulin was the main driver of bile acid remodelling, with the fermented dairy matrix further modifying this response. The more pronounced changes in colon content than in the liver are consistent with microbial regulation of bile acid metabolism in the intestine.

**Figure 3.**
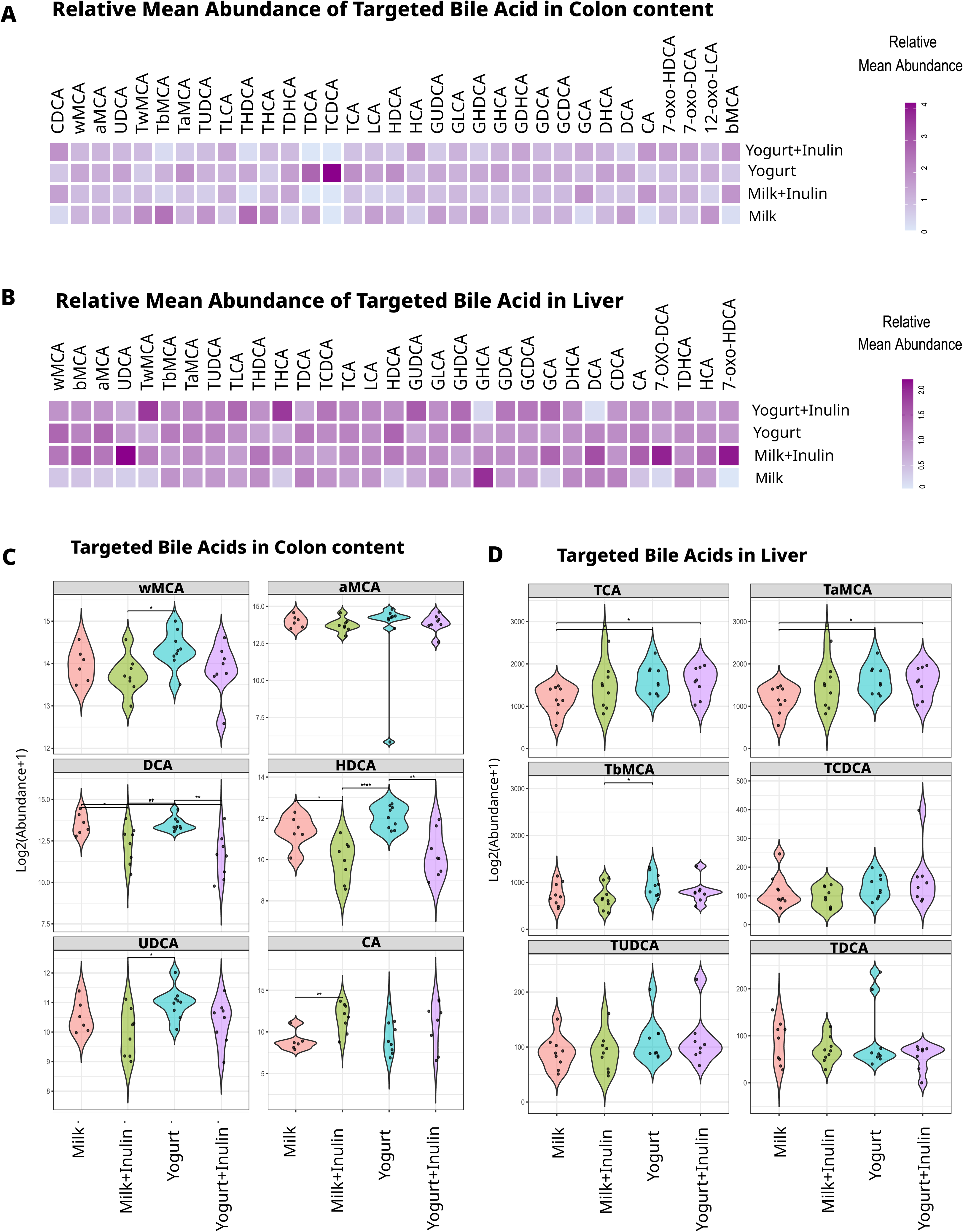
Targeted bile acid profiles in colon content and liver. A total of 33 bile acid species were quantified in colon content and liver samples using an in-house library. (A, C) Estimated differences in mean bile acid abundance between the diet groups in colon content (A) and liver (C); values represent the estimated change in mean abundance for each comparison. (B, D) Violin plots with overlaid box plots of bile acid species that were significantly altered (nominal P < 0.05) in colon content (B) and liver (D); violins show the distribution of log2-transformed abundances, boxes show the median and interquartile range (IQR), and points represent individual samples. Together, these panels show diet-dependent remodelling of bile acid composition in both colon content and liver. Full metabolite identifiers and all test statistics are provided in Supplementary Tables 5 (colon content) and 6 (liver).

### Dairy matrix and inulin reshape lipid- and bile acid-related pathways in the colon content and liver proteomes

Next, we analysed the proteomics data to investigate diet-associated changes in the colon content proteome. Group-wise differential abundance analysis revealed significant differences between the four dietary groups (Figure 4a_colon content). Among all pairwise comparisons, yogurt + inulin vs milk showed the highest number of significantly altered proteins, followed by yogurt vs milk + inulin. In contrast, yogurt + inulin vs milk + inulin showed the lowest number. Furthermore, 40 proteins were significantly altered in all three comparisons with the milk group (milk + inulin vs milk, yogurt vs milk and yogurt + inulin vs milk). These proteins therefore represent a consistent colonic response to the dietary interventions relative to milk alone, whether the intervention involved inulin, yogurt or both. We also identified proteins that were not detected in specific diet groups (Figure 4b_colon content). Most of these proteins were not detected, possibly because their levels were below the detection limit, in rats fed the milk or yogurt + inulin diets, suggesting diet-specific suppression of certain colon content proteins. For instance, Cilk1, Creg1 (predicted) and Nvl were not detected, or were close to the detection limit, in the milk group, and their abundance increased progressively in the yogurt, milk + inulin and yogurt + inulin groups, suggesting that both yogurt and inulin may promote their expression. In contrast, Muc2 and Igfbp6 were more abundant in the milk group and decreased with inulin and yogurt, indicating a possible suppressive effect of inulin and yogurt on these proteins. To explore the functional significance of these changes, we performed gene set enrichment analysis (GSEA) to identify metabolic pathways that were significantly altered by the diets (Figure 4c_colon content; Supplementary Table 8). This analysis revealed diet-driven changes in several lipid-associated pathways, particularly bile secretion, cholesterol metabolism, fatty acid metabolism, fatty acid degradation, steroid biosynthesis, pancreatic secretion, retrograde endocannabinoid signaling, estrogen signaling and PPAR signaling.

**Figure 4.**
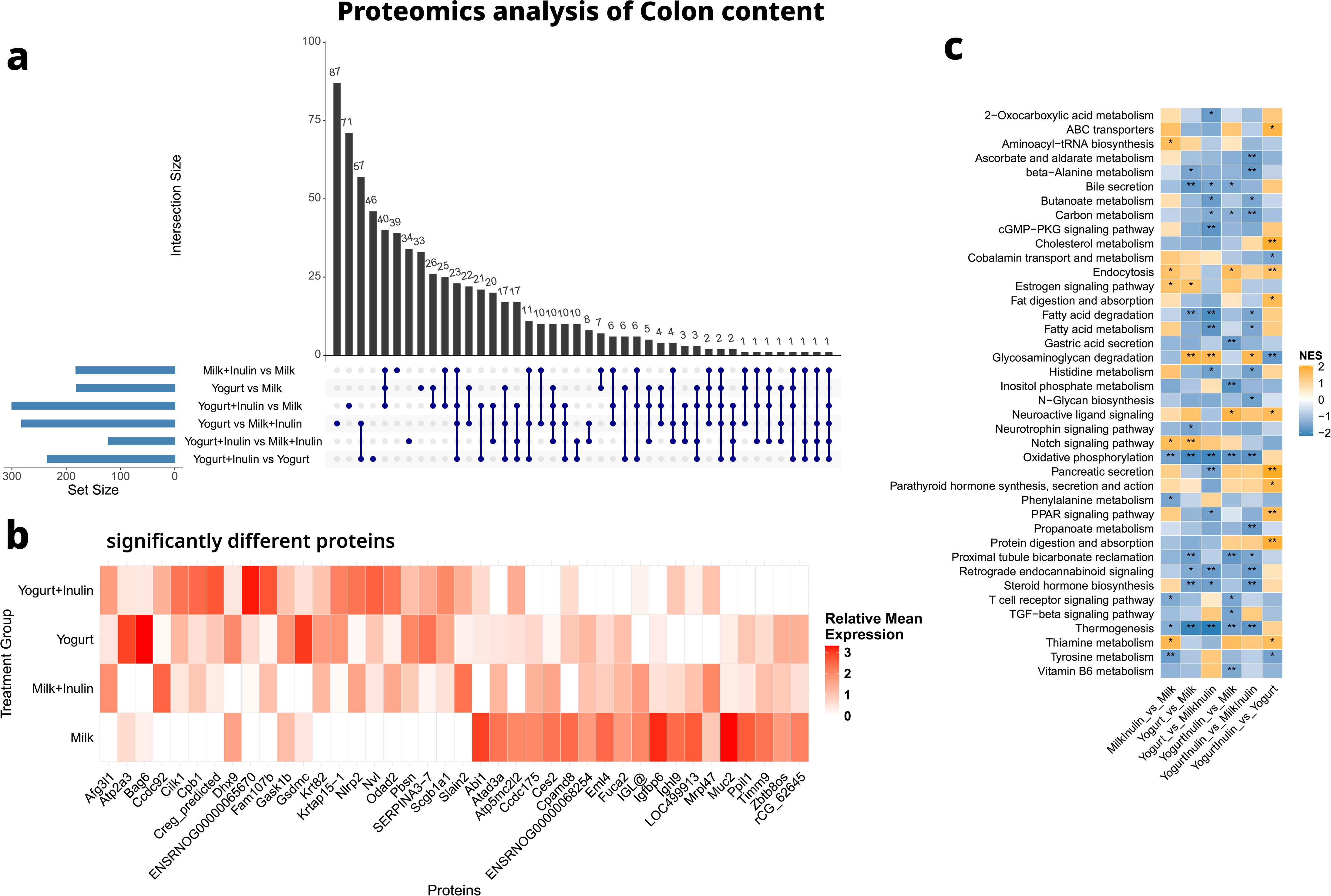
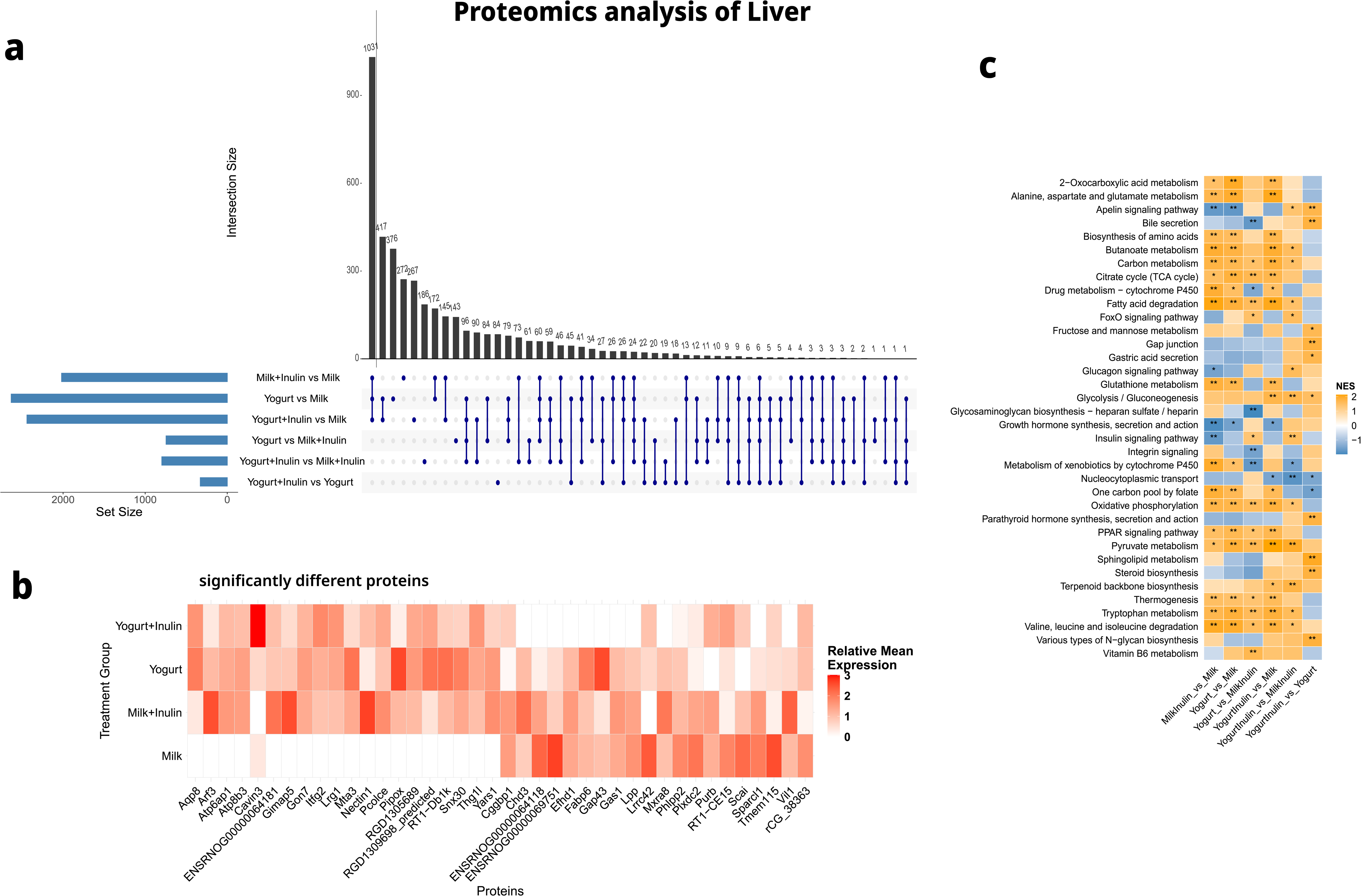
Effects of milk and yogurt, with or without inulin, on the colon content and liver proteomes. (a) UpSet plot of the number of significantly altered proteins in each pairwise comparison between the four dietary groups (milk, milk + inulin, yogurt and yogurt + inulin) and of the proteins shared between comparisons. Horizontal bars show the total number of significantly altered proteins in each comparison, and vertical bars show the number of proteins shared by the indicated comparisons. Pairwise comparisons were performed with the Wilcoxon rank-sum test, and proteins with a nominal P < 0.05 were considered significantly altered. (b) Heatmap of the relative mean abundance of proteins that were below the detection limit in one or more dietary groups. White indicates values below the detection limit, and the red gradient indicates increasing mean abundance. (c) Heatmap of the normalised enrichment scores (NES) of significantly altered metabolic pathways in each pairwise comparison, identified by gene set enrichment analysis (GSEA) with the KEGG pathway database. For display, the union of the top 10 significantly altered pathways in each comparison, ranked by GSEA P-value, is shown (full results in Supplementary Tables 8 and 10). Orange indicates a positive NES (pathway upregulation) and blue a negative NES (pathway downregulation). *P < 0.05, **P < 0.01, ***P < 0.001.

Group-wise comparison of the liver proteomics data showed similar diet-driven changes: the numbers of significantly altered proteins were notably higher in the milk + inulin vs milk, yogurt vs milk and yogurt + inulin vs milk comparisons than in the other comparisons (Figure 4b_liver). Furthermore, 1,031 proteins were altered in all three of these comparisons, suggesting a consistent hepatic response to the dietary interventions relative to milk alone, whether the intervention involved inulin, yogurt or both. As in colon content, some liver proteins were not detected in specific diet groups (Figure 4b_liver; Supplementary Table 9). For instance, Thg1l, Itfg2, Aqp8 and Lrg1 were not detected in the milk group, and their abundance increased progressively in the yogurt, milk + inulin and yogurt + inulin groups. In contrast, Gap43, Phlpp2 and Plxdc2 were more abundant in the milk group and decreased with inulin supplementation, indicating a possible suppressive effect of inulin on these proteins (Supplementary Table 9). GSEA further revealed diet-driven changes in hepatic metabolic pathways (Figure 4b_liver; Supplementary Table 10). Notably, amino acid and carbon metabolism pathways were predominantly upregulated in all pairwise comparisons. Among lipid-associated pathways, fatty acid degradation was upregulated in all pairwise comparisons except yogurt + inulin vs yogurt. In contrast, bile secretion, sphingolipid metabolism and steroid biosynthesis were upregulated only in the yogurt + inulin vs yogurt comparison. Cholesterol metabolism was upregulated in the milk + inulin vs milk, yogurt vs milk and yogurt + inulin vs milk comparisons (Supplementary Table 10; not shown in Figure 4). Several metabolically relevant pathways, including insulin, PPAR and FOXO signalling, were also significantly altered in these comparisons. Furthermore, cytochrome P450-mediated xenobiotic and drug metabolism pathways were upregulated in the milk + inulin vs milk, yogurt vs milk and yogurt + inulin vs milk comparisons, suggesting diet-driven modulation of hepatic detoxification capacity.

### Integrated analysis of multi-omics and physiological data

Next, we sought a systems-level overview of the diet-associated changes using MOFA. The model integrated five molecular layers measured in the same 25 animals: colon content proteomics (3,063 proteins), targeted colon content bile acid profiling (33 bile acids), untargeted colon content metabolomics (120 features), plasma NMR metabolomics (41 metabolites) and caecal microbiome composition (951 OTUs) (Figure 5A). This unsupervised approach identified nine latent factors that captured coordinated sources of variation across the omics layers while preserving dataset-specific information. All five layers contributed to the model (Supplementary Figure S8). The latent factors were then related to the physiological measurements (intestinal pH and bone strength).

**Figure 5.**
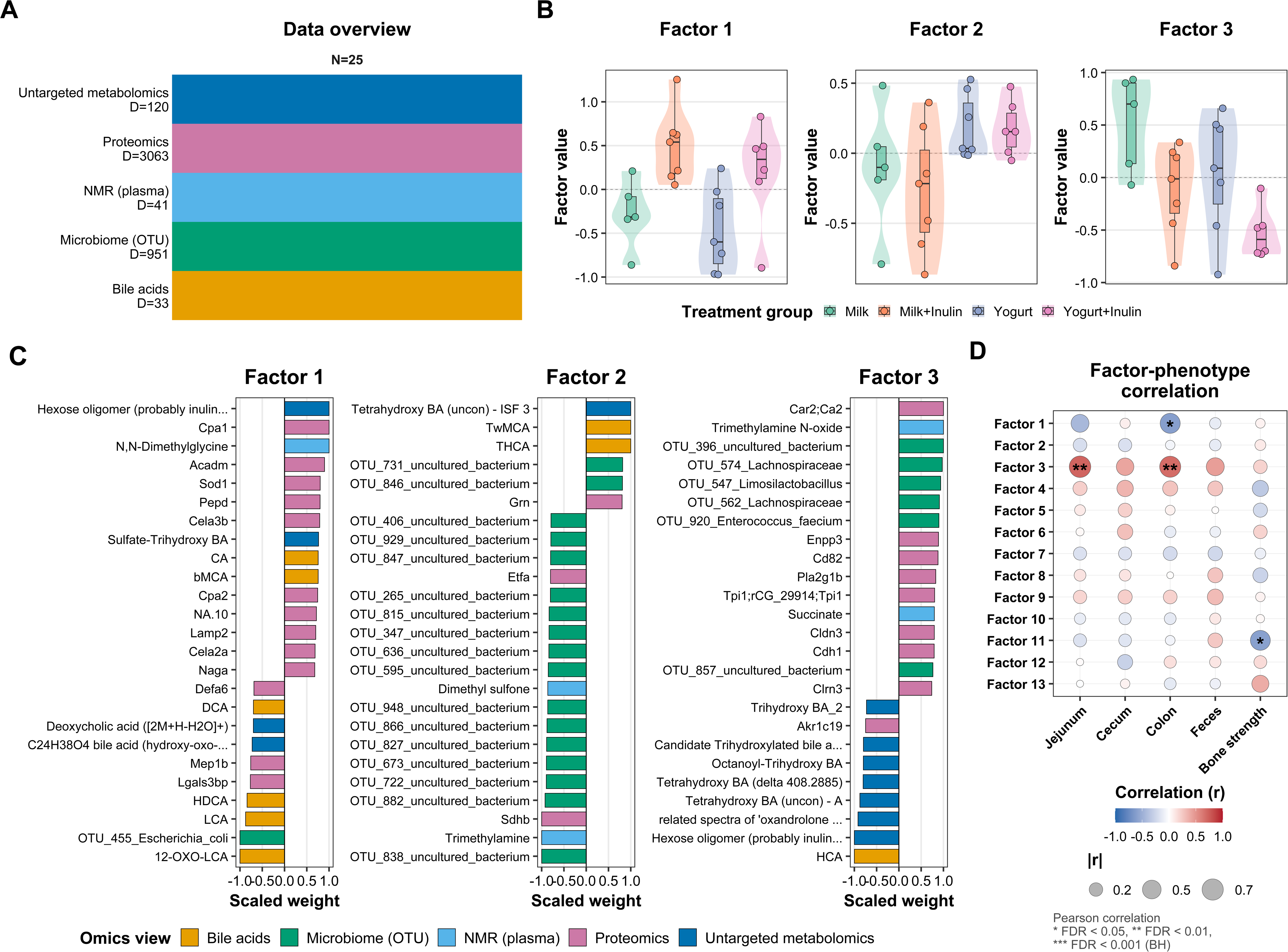
Multi-omics integration identifies coordinated host-microbiome metabolic signatures associated with intestinal physiology. (A) Overview of the datasets integrated by multi-omics factor analysis (MOFA) in 25 animals: untargeted colon content metabolomics, colon content proteomics, plasma NMR metabolomics, caecal microbiome (OTUs) and targeted colon content bile acids; D, number of features per dataset after quality filtering. (B) Beeswarm plots of sample scores on Factors 1-3 by dietary group (milk, milk + inulin, yogurt and yogurt + inulin; n = 5-7 per group). Each point represents one animal; violins show the distribution, boxes the median and interquartile range, and the dashed line marks zero. (C) The 25 features with the largest absolute weights on Factors 1-3, coloured by omics layer. Weights were scaled to the maximum absolute weight within each omics layer; positive and negative weights indicate features that increase or decrease, respectively, with the factor score. (D) Pearson correlations between the scores of the thirteen latent factors and pH in the jejunum, caecum, colon and faeces, and bone strength. Colour indicates the correlation coefficient (r) and bubble size its absolute value. P values were adjusted using the Benjamini-Hochberg procedure.

Factor 1 captured the largest proportion of variance in the integrated model. Sample scores on this factor varied considerably within groups, with a tendency towards lower scores in the yogurt-fed animals that was most pronounced in the milk + inulin group (Figure 5B). Its top-weighted features were dominated by host proteins, nearly all with positive weights (Figure 5C). These included pancreatic digestive enzymes (Cpa1, Cpa2, Cela2a and Cela3b), the lysosomal and autophagy-related proteins Lamp2 and Naga, the metabolic and stress-related proteins Acadm and Sod1, and the antimicrobial peptide Defa6. Factor 1 also loaded positively on an untargeted feature annotated as a sulfated trihydroxy bile acid, a hexose oligomer, plasma N, N-dimethylglycine (NMR), and the primary bile acids cholic acid (CA) and β-muricholic acid (βMCA). In contrast, the secondary bile acids deoxycholic acid (DCA), hyodeoxycholic acid (HDCA), lithocholic acid (LCA) and 12-oxo-LCA were the only top-ranked bile acids with negative weights. The predominance of concordantly loaded host proteins suggests that Factor 1 mainly reflects variation in host-derived (pancreatic and epithelial) protein content and metabolic activity in the colon content samples, which co-varied with specific microbial taxa and host–microbial co-metabolites.

Factor 2 most clearly distinguished the dairy matrix groups, with predominantly positive scores in yogurt-fed animals (yogurt and yogurt + inulin) and predominantly negative scores in milk-fed animals (milk and milk + inulin) (Figure 5B). Features with positive weights on Factor 2, which were therefore relatively more abundant in the yogurt-fed groups, included the bile acids tauro-ω-muricholic acid (TωMCA) and taurohyocholic acid (THCA), unconjugated trihydroxy bile acids, two OTUs (OTU_731 and OTU_846, both uncultured bacteria) and one host protein (Figure 5C).

Conversely, features with negative weights, which were relatively more abundant in the milk-fed groups, comprised fifteen OTUs of uncultured bacteria, plasma dimethyl sulfone and trimethylamine, and the mitochondrial proteins Etfa and Sdhb. These patterns indicate that yogurt feeding was associated with coordinated shifts in gut microbial composition and bile acid metabolism, including relatively higher abundance of the secondary bile acid TωMCA and the primary bile acid THCA.

Factor 3 clearly separated the dietary groups by inulin supplementation (Figure 5B) and significantly positively correlated with jejunal pH and with colonic pH (Figure 5D). It was dominated by host proteins, which accounted for 9 of its 25 top-weighted features, followed by microbial features (Figure 5C). Features with positive weights included the epithelial junction proteins Cldn3 and Cdh1 (adherens junctions), the membrane proteins Cd82 and Clrn3, the glycolytic enzyme Tpi1, the pancreatic phospholipase Pla2g1b and the bicarbonate-producing enzyme Car2 (Supplementary table S7). They also included plasma trimethylamine N-oxide (TMAO) and succinate, the top-ranked NMR metabolites, together with OTU_396 (uncultured bacterium), OTU_547 (*Limosilactobacillus*), OTU_562 and OTU_574 (*Lachnospiraceae*) and OTU_920 (*Enterococcus faecium*). Features with negative weights were mostly untargeted metabolites, such as trihydroxylated and tetrahydroxylated bile acids. Factor 3 thus links inulin supplementation to coordinated changes in epithelial barrier and secretory proteins, specific gut bacterial taxa and plasma TMAO. Factors 4 and 5 were driven mainly by host epithelial and secretory proteins and by the microbial metabolite trimethylamine (Supplementary Figure S9), and represented sources of variation largely independent of diet.

In the liver model, MOFA integrated five molecular layers measured in 29 animals: liver proteomics (7,899 proteins), targeted liver bile acid profiling (32 bile acids), untargeted colon metabolomics (105 features), plasma NMR metabolomics (41 metabolites) and caecal microbiome composition (951 OTUs) (Supplementary Figure S10A). The model identified 15 latent factors that captured coordinated variation across the omics layers while retaining dataset-specific information. As in the colon content model, the latent factors were then related to the physiological measurements (intestinal pH and bone strength). The microbiome layer had the highest variance explained, mainly through Factor 2 (16.4%), followed by proteomics Factor 3 and untargeted metabolomics Factor 1 (16.1% and 15%, respectively), whereas the other omics layers were less well explained (Supplementary Figure S11A).

Factor 1 accounted for the largest proportion of variance in the integrated model. Its sample scores were consistent within groups and were higher in the milk + inulin group. In contrast, Factor 3 scores were lower in the yogurt + inulin and milk + inulin groups than in the milk group (Supplementary Figure S10B). The highly weighted features of Factor 1 came from several omics layers; most were negatively weighted host proteins, including proteins involved in lysosomal regulation: Lamtor1, lysosomal membrane protein Lamp1, lysosomal membrane protein, fatty-acid metabolism, PPARα target Acot4, and TGF-β-induced transcriptional regulator Tsc22d1. The top-weighted features of Factor 2 were predominantly host proteins. Positively weighted proteins included those involved in protein trafficking Sec31a, Uso1, Lysosome/acidification Atp6v1a, only positively weighted bile acid was DHCA, microbial metabolites isobutyrate from NMR plasma and two bacterial OTU, OTU_749_Romboutsia_ilealis and OTU_779_uncultured_bacterium. The other negatively weighted features were microbial; the three with the highest weights were OTU_866, OTU_815 and OTU_636(all uncultured bacteria). Spermine-phenylvaleric acid (untargeted metabolomics) was also negatively weighted, and negatively weighted proteins are amino acid metabolism and mitochondrial Mccc1, Hgd, Mtch2; gene expression and translation Cnot1, Stat5b. Positively weighted Factor 3 features included only one microbiome OTU_910_Romboutsia and one bile acid DHCA. Negatively weighted features were predominantly proteins (21 proteins out of 25 features in factor 3) that were relatively low in the yogurt and yogurt + inulin groups (Supplementary Figure S10B, C). These proteins are mitochondrial energy metabolism related Cox7a21, Coa3, Hspe1, Nadk2, Slc25a12, smim26, Metabolism & transport related Ggct, RGN, Slc6a13 are highlighted. These included an untargeted metabolite annotated as L-methionine, Dimethyl sulfone of NMR plasma. Factor 3 also significantly positively correlated with jejunum pH (Supplementary Figure S10D).

## Discussion

Diet is a major determinant of gut microbial metabolism, yet current understanding has focused largely on well-characterised metabolites such as short-chain fatty acids (SCFAs) and the classical secondary bile acids. By combining targeted bile acid profiling, untargeted metabolomics, proteomics, microbiome profiling and MOFA, this study provides a comprehensive view of how dietary fibre, particularly inulin, reshapes the intestinal metabolic environment in the context of milk and yogurt matrices. Rather than affecting a single metabolic pathway, the dietary interventions induced coordinated changes in bile acid composition, microbially derived lipids, host and microbial proteins, microbial community structure and physiological traits, highlighting the extensive influence of diet on the functional output of the gut microbiome^29^.

Our major finding was that the intestinal bile acid profile changed with inulin supplementation in both dairy matrices. We detected changes in primary and secondary bile acids and in numerous previously uncharacterised bile acid-related features, indicating that dietary fibre influences not only the abundance of bile acids but also their chemical diversity. These findings are consistent with recent evidence that inulin promotes microbiota-dependent bile acid remodelling and improves host metabolism through altered bile acid signalling^16^. More broadly, recent discoveries have shown that microbial bile acid metabolism extends well beyond classical deconjugation and secondary bile acid formation to include amino acid-conjugated bile acids, bile acid reconjugation and other previously unrecognised transformations^30–34^. Our findings extend this emerging framework by identifying multiple diet-responsive bile acid-related features that remain unannotated and may represent novel microbial bile acid metabolites not yet captured in existing databases. Together, these observations emphasise the chemical diversity of the microbial bile acid metabolome and show the value of untargeted metabolomics for discovering previously unknown mediators of diet-microbiome interactions. Untargeted metabolomics also revealed several diet-responsive microbial lipid-like metabolites, including amino acid-containing lipid conjugates. Although dietary fibre research has emphasised SCFAs^35^, gut microbes produce a much broader repertoire of bioactive molecules that influence microbial ecology and host signalling^36,37^. The observed changes suggest that microbial lipid metabolism is an underappreciated component of dietary responses and support recent evidence that microbial conjugation reactions substantially expand the chemical diversity of the gut metabolome^31–33^.

Whereas metabolomics provides a functional readout of microbial activity, the complementary colon content and liver proteomics datasets give insight into how these metabolic changes are linked to host physiology through the gut-liver axis. Colon content proteomics, although still relatively underused, captures proteins from both the intestinal epithelium and the gut microbiota, providing a unique view of molecular processes in the intestinal lumen. In parallel, liver proteomics reflects host responses to gut-derived metabolites delivered through the portal circulation. Together, these datasets provide a systems-level perspective on gut-liver metabolic communication. We observed coordinated changes in intestinal proteins involved in amino acid metabolism (Apeh, Got1 and Npepl1), peptide processing (Dpp4, Mep1a and Mep1b), glutathione metabolism (Ggt1), membrane-associated metabolism (Vnn1) and purine metabolism (Entpd8). Many of these proteins are highly expressed in intestinal epithelial cells and contribute to nutrient digestion, epithelial homeostasis and barrier function^38,39^. These protein changes coincided with changes in microbial taxa, including Lacticaseibacillus paracasei, Enterococcus and several currently unclassified microorganisms, and with extensive remodelling of the intestinal metabolome. The liver proteome extended these observations beyond the intestinal lumen, suggesting that changes in microbial metabolism are accompanied by adaptive responses in hepatic metabolic pathways. Together with the changes in bile acids and microbial metabolites, these findings support growing evidence that microbial metabolism influences hepatic lipid metabolism, glucose homeostasis and inflammatory signalling through the gut-liver axis^34,40^. Although causality cannot be established, the coordinated responses in the intestinal lumen and liver suggest that dietary fibre remodels host physiology through interconnected gut-liver metabolic communication rather than isolated tissue-specific effects.

MOFA identified latent factors representing shared variation across the metabolomics, proteomics and microbiome data, which we then related to the physiological measurements. These factors were characterised by strong contributions from intestinal proteins, bile acids, amino acid metabolites, microbial taxa and several unidentified lipid-like molecules, indicating coordinated remodelling of host and microbial metabolism. Several factors were associated with intestinal pH and bone strength, although only the association of two colon model factor and three liver-model factors with jejunal pH, colonic pH and bone strength remained significant after correction for multiple testing. These associations suggest that the molecular signatures identified across the omics layers may be linked to measurable physiological outcomes^41,42^ . The association with intestinal pH highlights the central role of the luminal environment in regulating microbial metabolism. Fermentation-derived acidification alters microbial ecology, bile acid metabolism, enzyme activity and nutrient availability, suggesting that intestinal pH is not merely a consequence of fermentation but also an important determinant of microbial metabolic function. Likewise, the association between the integrated molecular signatures and bone strength raises the possibility that microbial metabolites beyond SCFAs, including bile acids and newly annotated lipid-like metabolites, contribute to systemic physiological responses. These mechanisms remain to be established, but they provide a basis for future mechanistic studies.

A major strength of this study is the integrated molecular characterisation of the gut ecosystem, combining colon content proteomics, liver proteomics, targeted bile acid profiling and untargeted metabolomics. Colon content proteomics captures both host- and microbiota-derived proteins in the intestinal lumen, whereas liver proteomics offers complementary insight into host metabolic responses and potential gut-liver crosstalk. Combined with untargeted metabolomics, this approach enabled the discovery of previously underappreciated microbially derived metabolites, including putative novel conjugated bile acids and other lipid-like molecules, extending current understanding of diet-microbiome interactions beyond the traditionally studied SCFAs. The study was conducted in a controlled rodent model, so direct translation to humans should be made with caution. However, this design provides a robust platform for generating mechanistic hypotheses that are difficult to address in human intervention studies. Future work should validate these findings in human cohorts and combine metagenomics, metatranscriptomics, isotope tracing and functional studies to elucidate the microbial origins, biosynthetic pathways and physiological roles of these newly identified conjugated metabolites and microbial lipids.

## Methods

### Study design

Thirty-six growing male NTac: SD rats (6 weeks old; Taconic Biosciences, Ll. Skensved, Denmark) were acclimatised for 1 week and then fed the experimental diets for 6 weeks to investigate the effects of the dairy matrix and dietary fibre on host metabolism and the gut microbiome. The study was approved by the Danish Animal Experimentation Inspectorate (licence no. 2025-12208) and conducted in accordance with EU Directive 2010/63/EU and the Danish Animal Experimentation Act. Housing, feeding and study design have been described previously^24^. The animals were randomly assigned to one of four dietary groups: milk, milk with 5% (w/w) inulin, yogurt or yogurt with 5% (w/w) inulin. At the end of the intervention, colon content, liver and plasma samples were collected for targeted bile acid profiling, untargeted LC-MS/MS metabolomics, proteomics and NMR metabolomics. Gut pH and physiological measurements were recorded and integrated with the molecular datasets using multi-omics factor analysis (MOFA). These included the mechanical strength of the femur, determined by a three-point bending test using a TMS-Touch texture analyser with a 500 N load cell (Food Technology Corporation, VA, USA). The load was applied at the mid-diaphysis at a crosshead speed of 1.0 mm min⁻¹.

### Sample collection and preprocessing

Colon content, liver and plasma samples were collected immediately after euthanasia and processed according to standard laboratory protocols. Samples were snap-frozen in liquid nitrogen and stored at -80 °C until analysis. Colon content and liver samples were weighed and homogenised in Milli-Q water and cold PBS, respectively (1:10, w/v), with zirconium oxide beads in a TissueLyser LT (QIAGEN) for 5 min at 50 oscillations per second.

### Monophasic extraction of metabolites and proteins

Metabolites and proteins were extracted simultaneously using the SIMPLIFY monophasic extraction protocol^27^. This protocol recovers polar metabolites (e.g. amino acids), semipolar metabolites (e.g. bile acids and lysophospholipids), nonpolar lipids and proteins from the same sample. Homogenate (40 µL) was extracted with 480 µL of crash solvent (MeOH:MTBE:IPA, 20:15:15, v/v/v), vortexed for 30 s, incubated on ice for 60 min and centrifuged at 9,400 × g for 3 min at 4 °C. The supernatants were filtered through a Supelco 55263-U filter plate (0.2 µm hydrophobic graded filter). For untargeted MS/MS and targeted bile acid analysis, 100 µL aliquots of the filtrate were transferred to HPLC vial inserts and evaporated under nitrogen (10 L/min) at 45 °C for 15-30 min. Dried extracts were stored at -80 °C and reconstituted before LC-MS analysis in 50 µL of LC-grade water (untargeted analysis) or MeOH: H₂O (4:6, v/v; bile acid analysis). Stable isotope-labelled internal standards representing amino acids, bile acids, lipids and other metabolite classes were added to the crash solvent before extraction for quality control and data normalisation (Supplementary Table 11).

### Targeted bile acid profiling

Targeted bile acid analysis was performed as described previously^43^. Briefly, 40ul was extracted with previously described SIMPLIFY method solvent containing isotope-labelled bile acid internal standards. Extracts were reconstituted in MeOH:H₂O (4:6, v/v) before LC-MS analysis. Chromatographic separation was performed on an ACQUITY PREMIER HSS T3 column (2.1 × 100 mm, 1.8 µm; Waters) using an ExionLC system (SCIEX) coupled to a TripleTOF 6600 mass spectrometer (SCIEX) operated in negative electrospray ionisation mode. Bile acids were identified by comparison with authentic standards based on accurate mass and retention time. Quantification was based on isotope-labelled internal standards, and data were processed with SCIEX OS (v3.0). Quality control included pooled QC samples, extraction blanks and authentic standards injected throughout the analytical sequence. Samples were analysed in randomised order and processed blind to group.

### Untargeted LC-MS/MS metabolomics

Untargeted metabolomics was performed by liquid chromatography-tandem mass spectrometry (LC-MS/MS). Analyses were performed on a ZenoTOF 7600 mass spectrometer (SCIEX) operated in positive ionisation mode. MS/MS spectra were acquired by information-dependent acquisition (IDA) for compound identification and characterisation.

### LC-MS/MS data preprocessing, molecular networking and CMMC-KB enrichment MZmine preprocessing

Raw LC-MS/MS data were processed with MZmine 4 (version 4.7.29) for feature detection, chromatographic deconvolution, isotope grouping, alignment and gap filling. During data import, mass detection was performed using the factor-of-lowest-signal approach, with noise factors of 3.5 for MS1 and 2.5 for MS/MS spectra. Chromatograms were constructed from MS1 data using the ADAP chromatogram builder, requiring a minimum of three consecutive scans, a minimum intensity of 1,000 in consecutive scans, a minimum feature height of 5,000, and an m/z tolerance of 0.002 m/z or 10 ppm. Chromatograms were smoothed with the Savitzky-Golay algorithm and resolved with the local minimum feature resolver (chromatographic threshold 0.9, minimum search range 0.2 min, minimum relative height 1%, minimum absolute height 5,000, minimum peak top/edge ratio 2, peak duration 0.01-1.0 min, minimum four data points). Isotopic features were grouped using an m/z tolerance of 0.0015 m/z or 5 ppm and a retention-time tolerance of 0.05 min, with a maximum charge of 2 and the most intense isotope selected as the representative feature. Feature lists were aligned across samples using the join aligner with an m/z tolerance of 0.0015 m/z or 5 ppm and a retention-time tolerance of 0.2 min; m/z and retention time were assigned weights of 3 and 1, respectively. Missing features were recovered using the multithreaded feature finder with an intensity tolerance of 20%, an m/z tolerance of 0.002 m/z or 20 ppm, and a retention-time tolerance of 0.2 min. Duplicate features were subsequently filtered using an m/z tolerance of 0.01 m/z or 20 ppm and a retention-time tolerance of 0.2 min.

### Annotation

Feature tables and MS/MS spectra were exported in CSV and MGF formats and analysed with the feature-based molecular networking (FBMN) workflow in GNPS2^28^. Spectra were annotated against the GNPS public spectral libraries with precursor and fragment ion mass tolerances of 0.01 Da, a minimum cosine similarity of 0.7 and at least five matched peaks. The GNPS2 job is available at https://gnps2.org/status?task=6cf387095ec840c5ab2566264a483ef5.

### Annotation verification

Annotations of features reported in the Results and in Figure 2 were checked manually. Co-eluting features (retention time difference ≤ 0.1 min) whose m/z values differed by common ion forms ([M+H] ⁺, [M+NH₄] ⁺, [M+Na] ⁺, [M+H-nH₂O] ⁺ and dimers) were treated as the same compound, and the feature with the strongest statistical support was retained. For spectral libraries designed based on repository-scale analysis, the presence of diagnostic ions was confirmed with post-networking MassQL queries^44,45^. For matches to the bile acid modifications library^46^, the bile acid query was applied with a relative intensity threshold of 0.5%. For matches to the carnitine library^47^, the original carnitine query was applied; features that did not pass were considered unannotated. Spectra were also screened for polyethylene glycol (PEG) signatures (consecutive 44.026 Da losses)^48^; such features were classed as contaminants and excluded. Annotations correspond to Metabolomics Standards Initiative level 2, or level 3 where only the compound class could be assigned^49^. Revised annotations are listed in Supplementary Table 12.

### CMMC enrichment

Evidence for a microbial source was assessed with the Collaborative Microbial Metabolite Centre knowledge base (CMMC-KB)^50^. The CMMC network enrichment workflow in GNPS2 was run on the FBMN job and can be accessed at https://gnps2.org/status?task=04a58fe2a8e546b7bf81696bcc18878e, in which the following parameters were used: precursor and fragment ion mass tolerances of 0.01 Da, a minimum cosine similarity of 0.7, and at least 5 matching fragments. This analysis matches the MS/MS spectra of the dataset to CMMC-KB reference spectra and transfers the curated source of each annotation (e.g. microbial, host or diet), facilitating biological interpretation. Features whose CMMC-KB match lists a microbial source are marked with an asterisk in Figure 2; this indicates that a spectrally similar compound has previously been reported as microbially produced or modified.

### Proteomics

Proteins extracted from the monophasic workflow were solubilised in 8 M urea buffer, reduced with 10 mM dithiothreitol, alkylated with 40 mM iodoacetamide and digested overnight with sequencing-grade modified trypsin (Promega). Peptides were desalted on a Sep-Pak tC18 96-well plate (Waters), dried and analysed on an Evosep One LC system (Evosep) coupled through a CaptiveSpray nanoelectrospray ionisation source to a timsTOF fleX MALDI-2 mass spectrometer (Bruker Daltonics). Peptides were separated on an Evosep Performance column (150 µm × 15 cm, 1.5 µm C18 beads; Evosep) using the 30-samples-per-day method, and data were acquired by data-independent acquisition parallel accumulation-serial fragmentation (dia-PASEF) covering m/z 350-1,100, with two ion mobility windows per dia-PASEF scan.

Raw data were processed in Spectronaut (version 20.1.250624.92449; Biognosys) using the directDIA+ (Deep) workflow and searched against the UniProt Swiss-Prot/TrEMBL Rattus norvegicus database (92,915 entries, release 2025_01) supplemented with common contaminants^51^. Trypsin/P specificity was used, allowing up to two missed cleavages and peptides of 7-52 amino acids. Carbamidomethylation of cysteine was specified as a fixed modification, and methionine oxidation and protein N-terminal acetylation as variable modifications. Peptide-spectrum match, peptide, and protein-group false-discovery rates were controlled at 1%. Protein inference used the IDPicker algorithm. Label-free protein quantities were derived from MS2 fragment-ion peak areas using the automatic protein LFQ workflow in Spectronaut, with interference correction and cross-run normalisation.

### NMR metabolomics

NMR metabolomics of plasma was performed as described previously^24^. ¹H NMR spectra were acquired on a Bruker Avance IVDr 600 MHz spectrometer (Bruker BioSpin, Rheinstetten, Germany) equipped with a 5 mm BBI probe, an automated tuning and matching accessory (ATMA™), a BCU-I temperature unit and a SampleJet sample changer cooled to 5 °C. Spectra were acquired at 300 K using a one-dimensional NOESY pulse sequence with a relaxation delay of 4 s, a spectral width of 17,857.14 Hz, 128 scans and an acquisition time of 2.75 s. Before analysis, plasma samples were thawed and filtered by centrifugation at 14,000 × g for 60 min through 10 kDa Amicon Ultra filters (Merck Millipore, Cork, Ireland). After phase and baseline correction, metabolites were identified and quantified using Chenomx NMR Suite (version 8.6; Chenomx Inc., Edmonton, Alberta, Canada).

### Gut microbiome analysis

Gut bacterial composition was determined by 16S rRNA gene amplicon sequencing as described previously^24^. Briefly, total DNA was extracted from 100 mg of caecal or colon content using the Bead-Beat Micro AX Gravity kit (A&A Biotechnology, Gdańsk, Poland). Amplicon libraries were prepared from 5 ng/µL DNA by a two-step PCR targeting the full-length 16S rRNA gene (primer mix UMI_338ab_F/UMI_1391_R and UMI27ab_F/UMI_1540_R). PCR1 products were cleaned with magnetic UMI beads and an ethanol wash, and sample barcodes were then added during a 33-cycle second PCR (PCR2). After quality control by gel electrophoresis (∼1,500 bp), samples were pooled (5 µL each) in an RNase-free tube together with negative and positive (mock community) controls. Pooled samples were further cleaned using magnetic UMI beads and ethanol wash.

Sequencing was performed on the Oxford Nanopore Technologies (ONT) platform with an R10.4.1 flow cell on a [MinION/GridION] device. Basecalled FASTQ reads were demultiplexed, quality-filtered, trimmed and clustered into operational taxonomic units (OTUs) using the Long Amplicon Consensus Analysis workflow (LACA; https://github.com/yanhui09/laca). The resulting taxonomy, phylogenetic tree and count table were imported into R for downstream analysis using a curated 16S rRNA gene amplicon workflow (https://github.com/farhadm1990/16S-rRNA-amplicon/blob/main/R_steps.md).

### Statistical analysis

Statistical analyses were performed in R (4.4.1). Differential abundance analysis of metabolites and proteins abundance between dietary groups were assessed using wilcoxon rank-sum tests. The milk diet served as the reference group. For untargeted metabolomics, relative mean abundance was calculated for each group as the group mean relative to the Milk group. Before analysis, data were log2-transformed, and missing values were excluded. P values were adjusted for multiple testing using the Benjamini-Hochberg false discovery rate (FDR) correction. Statistical significance was defined as FDR < 0.05 unless otherwise stated. Spearman correlation coefficients were calculated using the cor() function in R, and visualisation was performed using ggplot2 and additional R packages. Statistical analyses were performed in R (v4.4.1). Differences between the four dietary groups (Milk, Milk+Inulin, Yogurt and Yogurt+Inulin) were assessed with two-sided Wilcoxon rank-sum tests for all six pairwise comparisons, and global differences in bile acid and metabolite profiles by permutational multivariate analysis of variance (PERMANOVA). Sample sizes are given in the figure legends, and P < 0.05 was considered significant unless stated otherwise. Data were processed with dplyr, tidyr, purrr, tibble, stringr, stringi, forcats, readxl, openxlsx and writexl. Statistical testing used the stats package, rstatix and vegan. Enrichment analyses used clusterProfiler, DOSE, enrichplot, pathview and org.Rn.eg.db.

For proteomics, all analyses were performed in R (v4.5.0). Protein intensities from colon content and liver were analysed separately. Proteins without any quantified value were removed (636 in colon content and 49 in liver), and remaining missing values were set to zero. Each protein was compared between groups with pairwise Wilcoxon rank-sum tests, fold changes were calculated as ratios of group means, and P values were adjusted with the Benjamini-Hochberg procedure across the pairwise comparisons of each protein. Proteins with nominal P < 0.05 were used for exploratory intersection (UpSet) analysis, and the relative mean abundances of the top proteins detected in only one group of a comparison were displayed as a heatmap. In colon content, proteins consistently altered by the combined intervention were defined as those with P ≤ 0.01 between yogurt + inulin and milk and the same direction of change in milk + inulin and yogurt versus milk.

Gene set enrichment analysis (GSEA) was performed for each comparison using clusterProfiler. Genes were ranked by sign (log2 fold change) × -log10(P value)^52^, mapped to Entrez IDs (org.Rn.eg.db) and tested against rat (Rattus norvegicus) KEGG pathways with 1,000 permutations and gene set sizes of 3-500. P values were adjusted with the Benjamini-Hochberg procedure, and pathways related to human disease or infection were excluded from display.

Two MOFA2 models were built using animals with complete data. The colon model (n = 25) integrated colon content proteomics (3,063 proteins), targeted bile acids (33), untargeted colon content metabolomics (120 features), plasma NMR metabolomics (41 metabolites) and caecal microbiome data (951 OTUs). The liver model (n = 29) integrated liver proteomics (7,899 proteins), targeted bile acids (32), untargeted liver metabolomics (105 features), and the same plasma NMR and microbiome data. Untargeted features with missing values or annotation flags, and features with zero values in all samples, were removed. Bile acid, untargeted and NMR data were log2(x + 1)-transformed, OTU abundances were CLR-transformed, proteomics intensities were used as provided, and remaining missing values were set to zero. Each view was scaled to unit variance. Models were trained with 15 initial factors, Gaussian likelihoods and the medium convergence mode (maximum 1,000 iterations, seed 12345), and inactive factors were removed (nine factors remained in the colon model and [n] in the liver model). Feature weights were scaled to the maximum absolute weight within each view. Factor scores were correlated with jejunal, caecal, colonic and faecal pH and with bone strength using Pearson correlation, with Benjamini–Hochberg correction across all factor–phenotype pairs within each model. Multi-omics integration used MOFA2 (v1.14.0) with the Python package mofapy2 via reticulate. Figures were generated with ggplot2, ggpubr, ggrepel, ggbeeswarm, patchwork, UpSetR, viridis and RColorBrewer.

## Data availability

The metabolomics datasets generated during this study have been deposited in the MassIVE repository. MassIVE accession: MSV000098993. The Feature-Based Molecular Networking workflow is available through GNPS2: GNPS task ID: https://gnps2.org/status?task=6cf387095ec840c5ab2566264a483ef5 Proteomics raw data and search outputs will be deposited to the ProteomeXchange Consortium via the PRIDE partner repository.

## Code availability

R scripts used for data processing, statistical analyses and figure generation will be available soon: The code will be uploaded to GitHub, Zenodo or a repository link by the author.

## Acknowledgements

We thank the Turku Bioscience Metabolomics Core facility for assistance with metabolomics analyses. We would like to extend our special thanks to Matilda Kråkström from Turku Bioscience Metabolomics Core for cross-checking the targeted bile acid analyses. We also thank the Turku Proteomics Facility, where proteomics analyses were performed, supported by Biocenter Finland.

