## Supplementary Tables for "Decoding emerging microbial lipids and proteins in diet-gut-liver crosstalk": Supplementary_Figure_S3.pdf

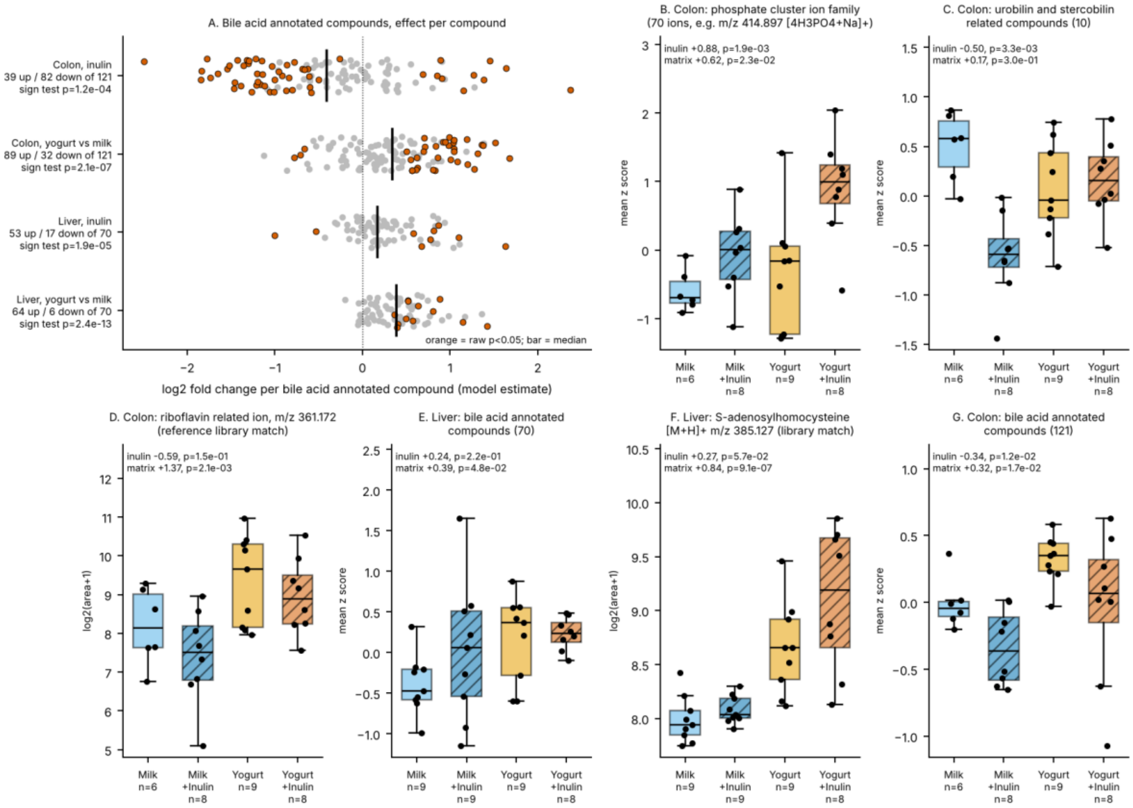


Fig. A (provisional). Ion forms merged (3,742 compounds from 5,026 features). Model: matrix + inulin + interaction on log2(area+1) or on the mean z score; effects in log2 or z units; raw p shown. Hatched = inulin groups. Points = animals. Annotations are library level.
