## Supplementary Tables for "Decoding emerging microbial lipids and proteins in diet-gut-liver crosstalk": Supplementary_Figure_S4.pdf

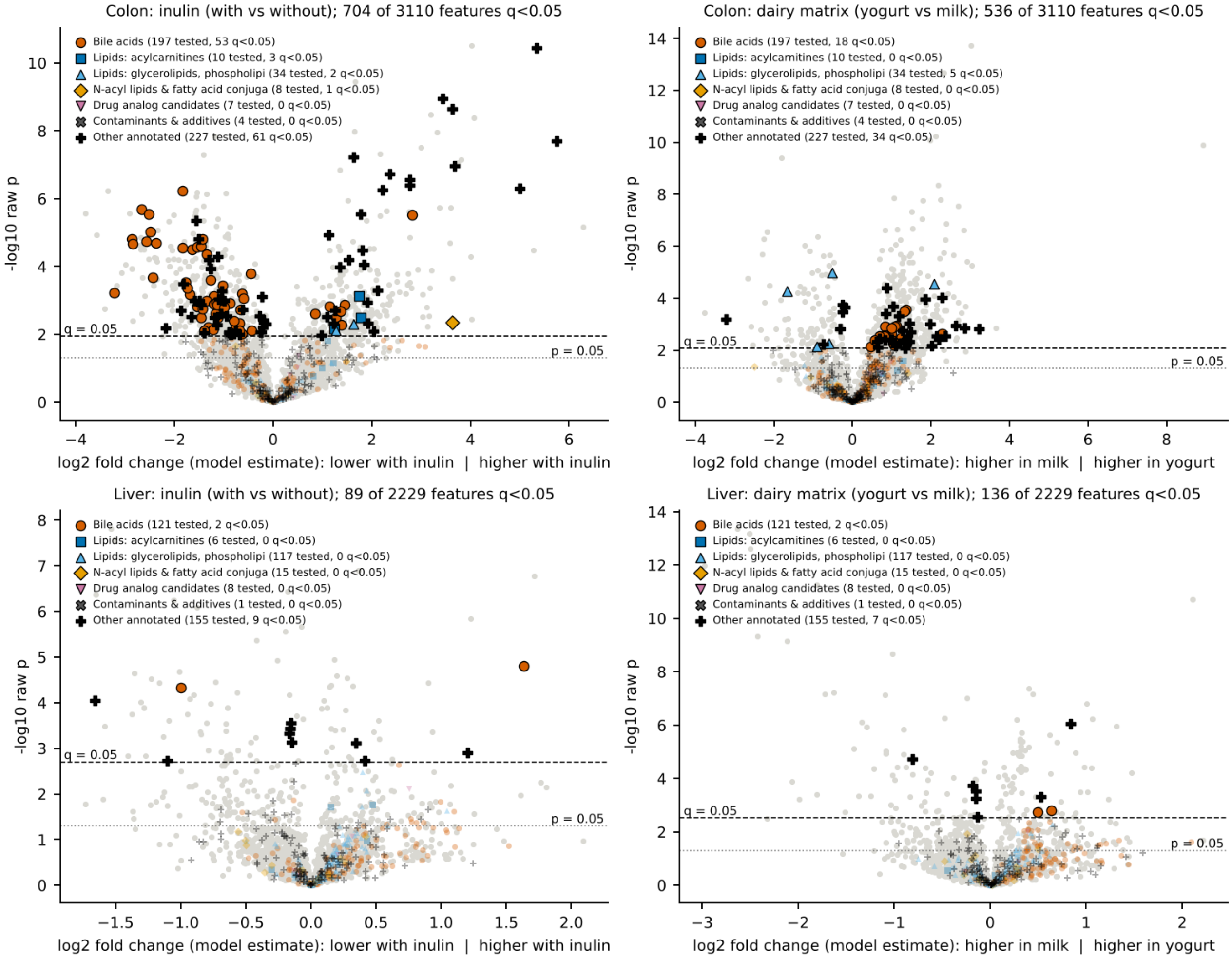


Each point is one feature that passed the blank and prevalence filters. Linear model on log2(area+1): matrix + inulin + interaction; q = Benjamini Hochberg across features. Large outlined symbols: annotated and $q<0.05$. Light grey: unannotated. Symbol shape and color give the class.
