## Supplementary figures and images for "Decoding emerging microbial lipids and proteins in diet-gut-liver crosstalk"

### Supplementary_Figure_S1.pdf

#### Differential Fecal Metabolites per Category (Nominal p < 0.05)

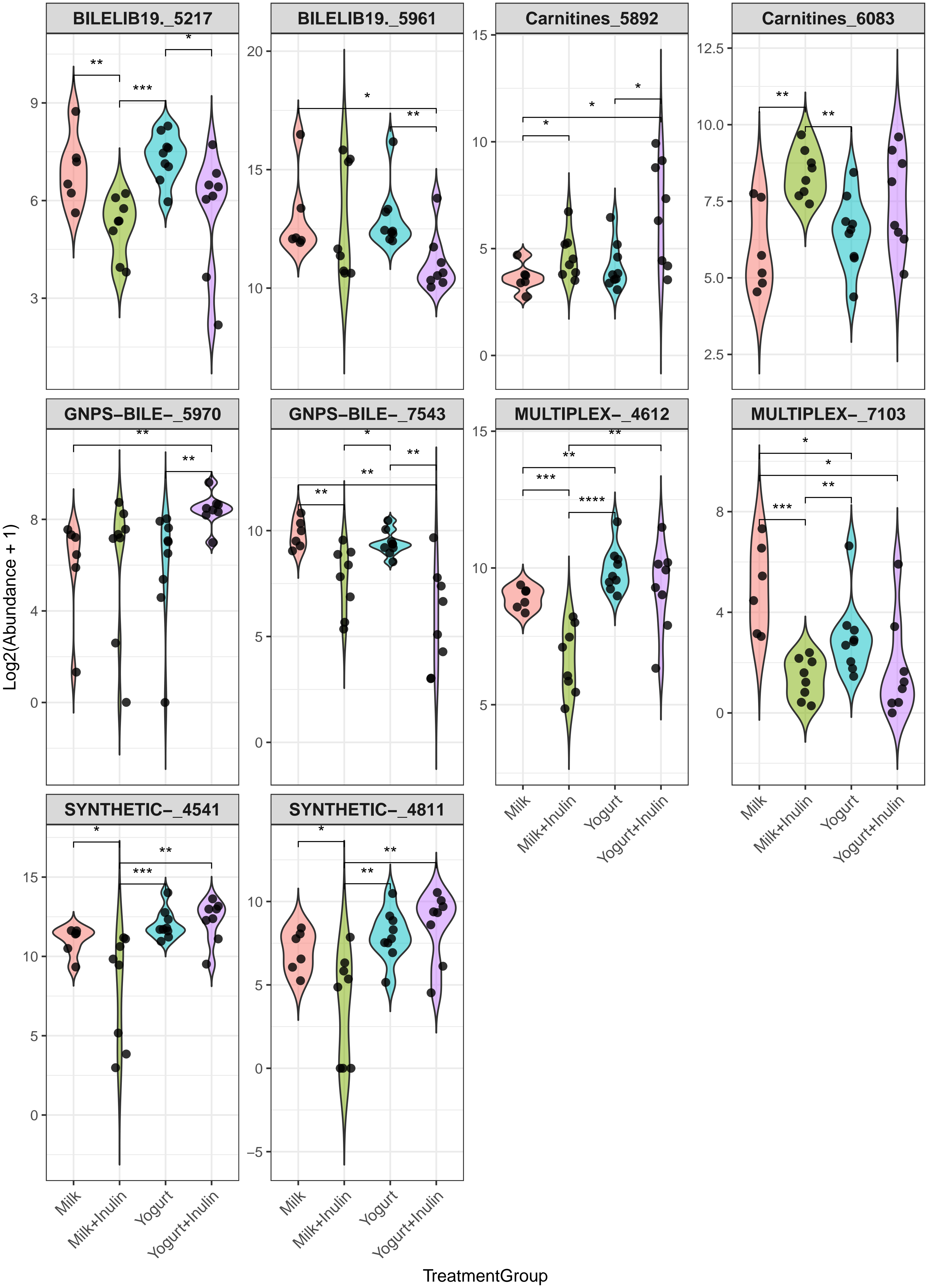

### Supplementary_Figure_S2.pdf

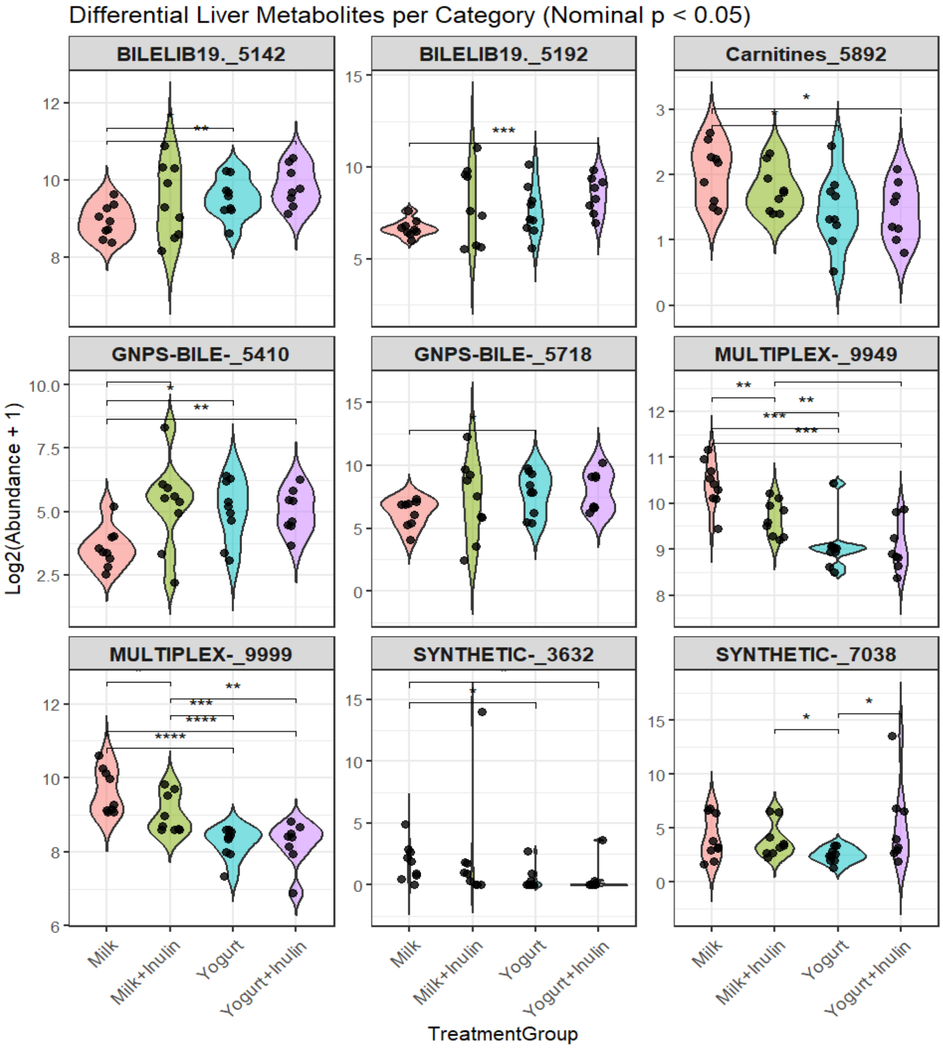

Differential Liver Metabolites per Category (Nominal p < 0.05)
Log2(Abundance + 1)
BILELIB19._5142
12
10
8
*
**
BILELIB19._5192
15
10
5
***
Carnitines_5892
3
2
1
0
*
*
GNPS-BILE-_5410
10.0
7.5
5.0
2.5
*
**
GNPS-BILE-_5718
15
10
5
0
*
MULTIPLEX-_9949
12
11
10
9
8
**
**
***
***
MULTIPLEX-_9999
12
10
8
6
*
**
***
****
****
SYNTHETIC-_3632
15
10
5
0
*
*
SYNTHETIC-_7038
15
10
5
0
*
*
Milk
Milk+Inulin
Yogurt
Yogurt+Inulin
Milk
Milk+Inulin
Yogurt
Yogurt+Inulin
Milk
Milk+Inulin
Yogurt
Yogurt+Inulin
TreatmentGroup

### Supplementary_Figure_S5.pdf

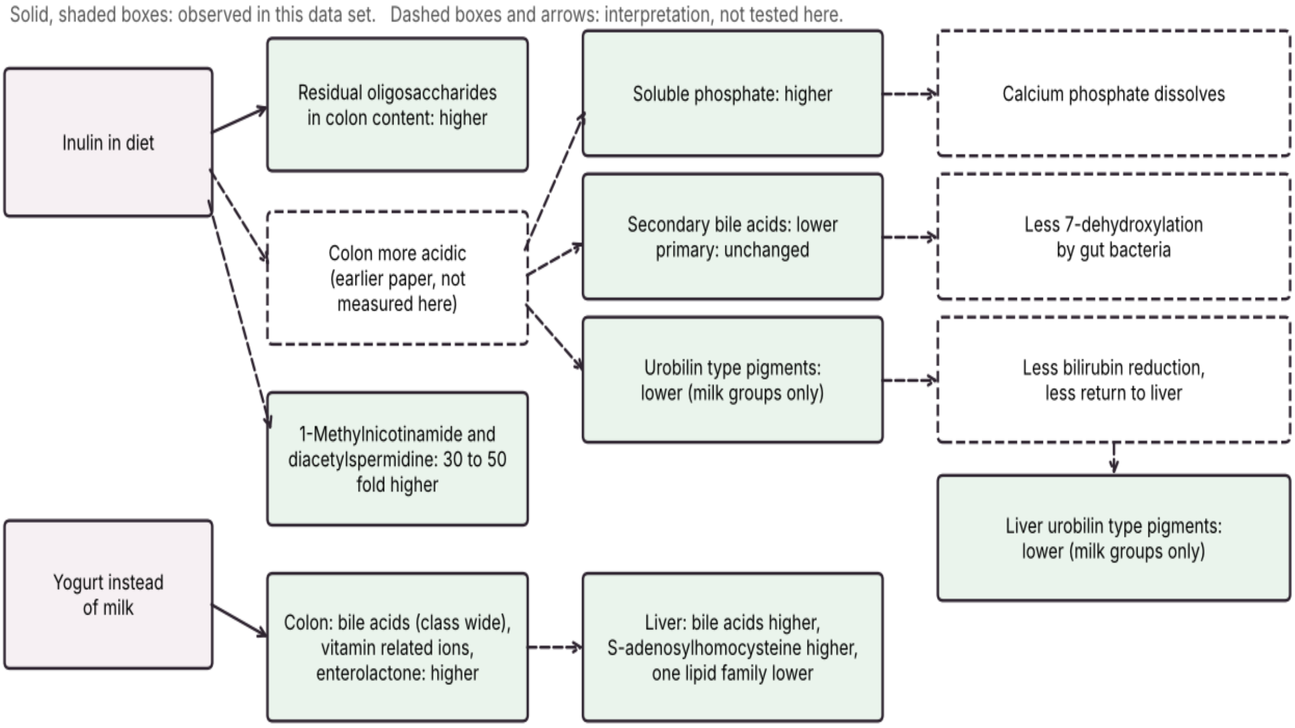

Solid, shaded boxes: observed in this data set. Dashed boxes and arrows: interpretation, not tested here.
Inulin in diet
Residual oligosaccharides in colon content: higher
Colon more acidic (earlier paper, not measured here)
1-Methylnicotinamide and diacetylspermidine: 30 to 50 fold higher
Soluble phosphate: higher
Secondary bile acids: lower primary: unchanged
Urobilin type pigments: lower (milk groups only)
Calcium phosphate dissolves
Less 7-dehydroxylation by gut bacteria
Less bilirubin reduction, less return to liver
Liver urobilin type pigments: lower (milk groups only)
Yogurt instead of milk
Colon: bile acids (class wide), vitamin related ions, enterolactone: higher
Liver: bile acids higher, S-adenosylhomocysteine higher, one lipid family lower

### Supplementary_Figure_S6.pdf

#### Nominally Significant Targeted Bile Acids

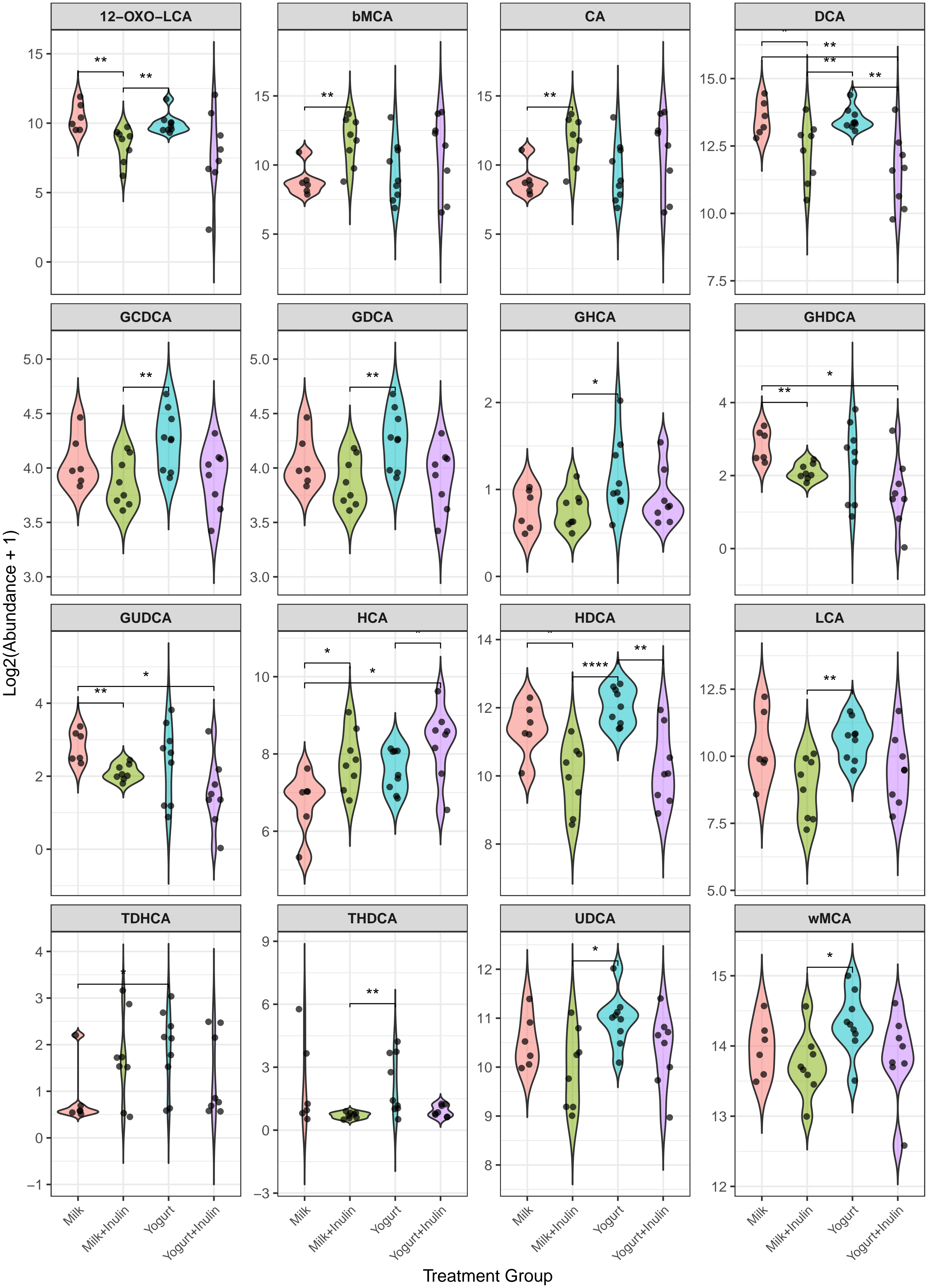

### Supplementary_Figure_S7.pdf

#### Nominally Significant Targeted Bile Acids

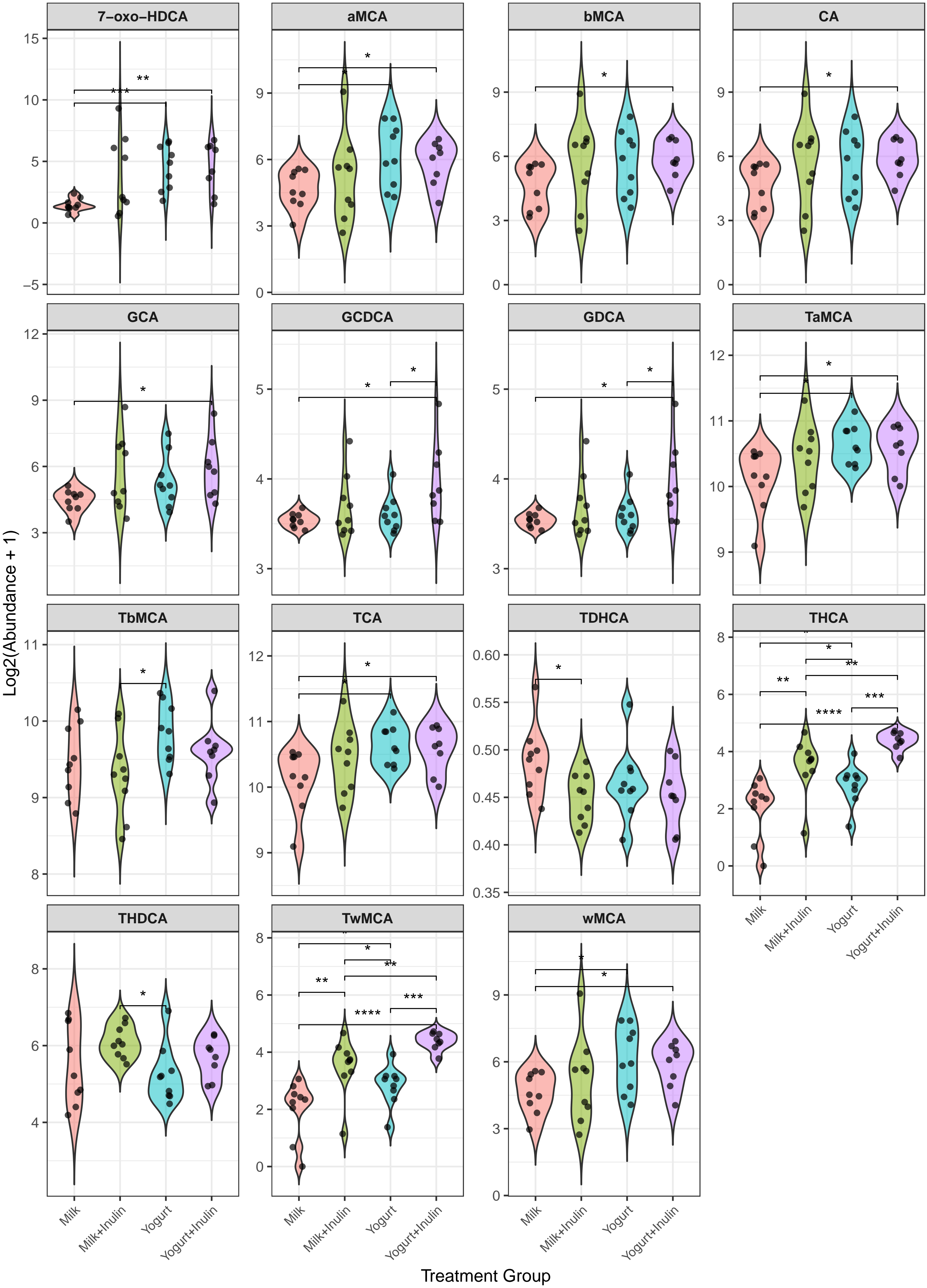

### Supplementary_Figure_S8.pdf

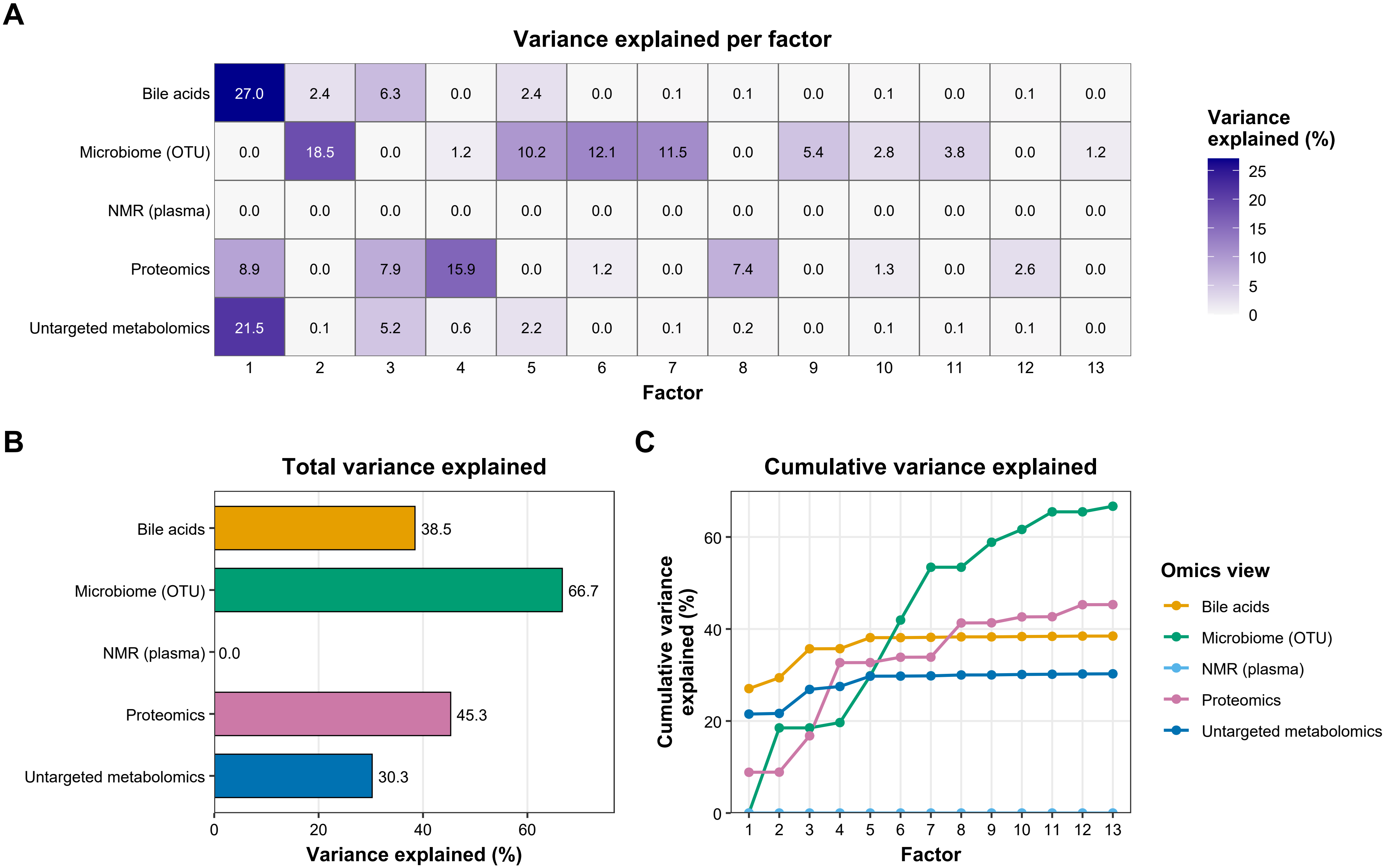

A
Variance explained per factor
Bile acids 27.0 2.4 6.3 0.0 2.4 0.0 0.1 0.1 0.0 0.1 0.0 0.1 0.0
Microbiome (OTU) 0.0 18.5 0.0 1.2 10.2 12.1 11.5 0.0 5.4 2.8 3.8 0.0 1.2
NMR (plasma) 0.0 0.0 0.0 0.0 0.0 0.0 0.0 0.0 0.0 0.0 0.0 0.0 0.0
Proteomics 8.9 0.0 7.9 15.9 0.0 1.2 0.0 7.4 0.0 1.3 0.0 2.6 0.0
Untargeted metabolomics 21.5 0.1 5.2 0.6 2.2 0.0 0.1 0.2 0.0 0.1 0.1 0.1 0.0
1 2 3 4 5 6 7 8 9 10 11 12 13
Factor
Variance explained (%)
25
20
15
10
5
0
B
Total variance explained
Bile acids 38.5
Microbiome (OTU) 66.7
NMR (plasma) 0.0
Proteomics 45.3
Untargeted metabolomics 30.3
0 20 40 60
Variance explained (%)
C
Cumulative variance explained
Cumulative variance explained (%)
60
40
20
0
1 2 3 4 5 6 7 8 9 10 11 12 13
Factor
Omics view
Bile acids
Microbiome (OTU)
NMR (plasma)
Proteomics
Untargeted metabolomics

### Supplementary_Figure_S9.pdf

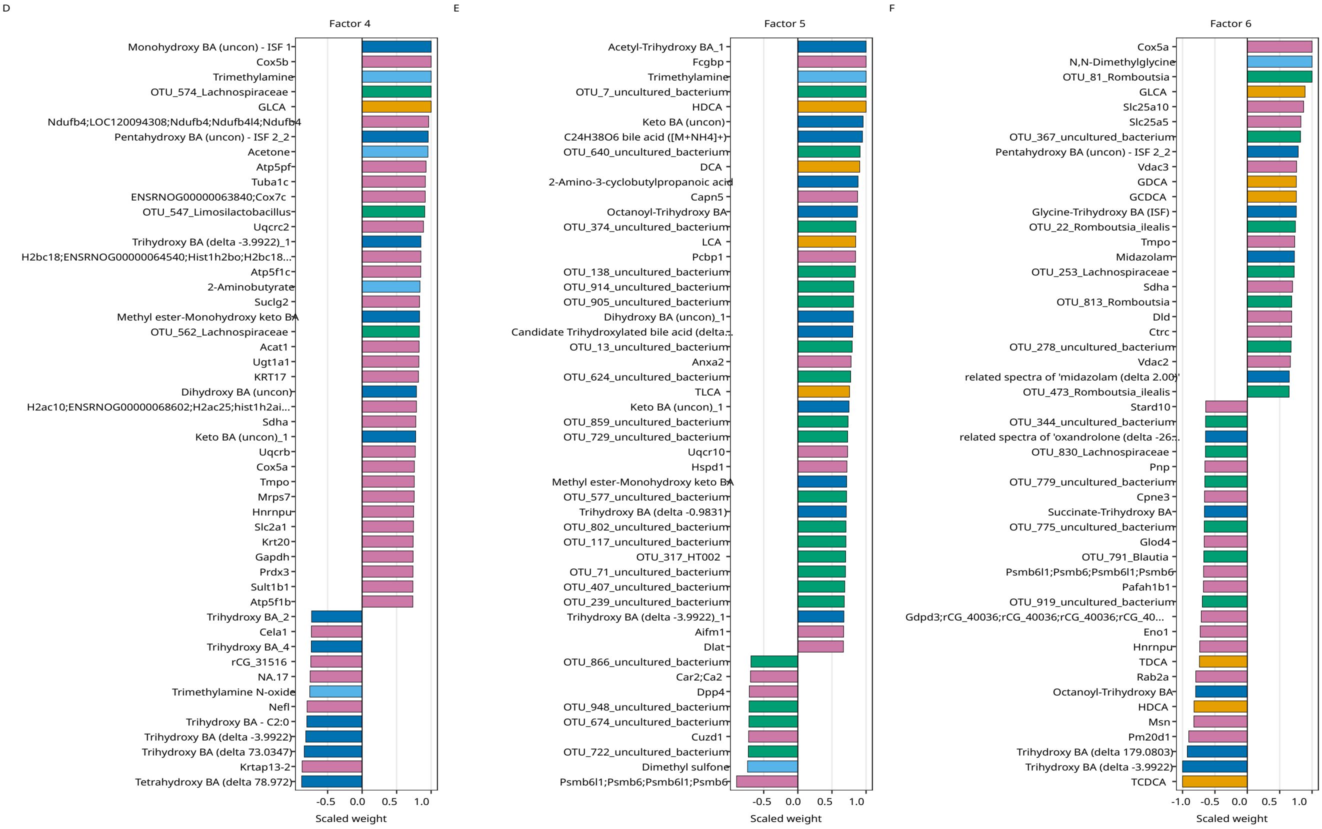

D
Factor 4
Monohydroxy BA (uncon) - ISF 1
Cox5b
Trimethylamine
OTU_574_Lachnospiraceae
GLCA
Ndufb4;LOC120094308;Ndufb4;Ndufb4l4;Ndufb4
Pentahydroxy BA (uncon) - ISF 2_2
Acetone
Atp5pf
Tuba1c
ENSRNOG00000063840;Cox7c
OTU_547_Limosilactobacillus
Uqcrc2
Trihydroxy BA (delta -3.9922)_1
H2bc18;ENSRNOG00000064540;Hist1h2bo;H2bc18...
Atp5f1c
2-Aminobutyrate
Suclg2
Methyl ester-Monohydroxy keto BA
OTU_562_Lachnospiraceae
Acat1
Ugt1a1
KRT17
Dihydroxy BA (uncon)
H2ac10;ENSRNOG00000068602;H2ac25;hist1h2ai...
Sdha
Keto BA (uncon)_1
Uqcrb
Cox5a
Tmpo
Mrps7
Hnrnpu
Slc2a1
Krt20
Gapdh
Prdx3
Sult1b1
Atp5f1b
Trihydroxy BA_2
Cela1
Trihydroxy BA_4
rCG_31516
NA.17
Trimethylamine N-oxide
Nefl
Trihydroxy BA - C2:0
Trihydroxy BA (delta -3.9922)
Trihydroxy BA (delta 73.0347)
Krtap13-2
Tetrahydroxy BA (delta 78.972)
-0.5 0.0 0.5 1.0
Scaled weight
E
Factor 5
Acetyl-Trihydroxy BA_1
Fcgbp
Trimethylamine
OTU_7_uncultured_bacterium
HDCA
Keto BA (uncon)
C24H38O6 bile acid ([M+NH4]+)
OTU_640_uncultured_bacterium
DCA
2-Amino-3-cyclobutylpropanoic acid
Capn5
Octanoyl-Trihydroxy BA
OTU_374_uncultured_bacterium
LCA
Pcbp1
OTU_138_uncultured_bacterium
OTU_914_uncultured_bacterium
OTU_905_uncultured_bacterium
Dihydroxy BA (uncon)_1
Candidate Trihydroxylated bile acid (delta...
OTU_13_uncultured_bacterium
Anxa2
OTU_624_uncultured_bacterium
TLCA
Keto BA (uncon)_1
OTU_859_uncultured_bacterium
OTU_729_uncultured_bacterium
Uqcr10
Hspd1
Methyl ester-Monohydroxy keto BA
OTU_577_uncultured_bacterium
Trihydroxy BA (delta -0.9831)
OTU_802_uncultured_bacterium
OTU_117_uncultured_bacterium
OTU_317_HT002
OTU_71_uncultured_bacterium
OTU_407_uncultured_bacterium
OTU_239_uncultured_bacterium
Trihydroxy BA (delta -3.9922)_1
Aifm1
Dlat
OTU_866_uncultured_bacterium
Car2;Ca2
Dpp4
OTU_948_uncultured_bacterium
OTU_674_uncultured_bacterium
Cuzd1
OTU_722_uncultured_bacterium
Dimethyl sulfone
Psmb6l1;Psmb6;Psmb6l1;Psmb6
-0.5 0.0 0.5 1.0
Scaled weight
F
Factor 6
Cox5a
N,N-Dimethylglycine
OTU_81_Romboutsia
GLCA
Slc25a10
Slc25a5
OTU_367_uncultured_bacterium
Pentahydroxy BA (uncon) - ISF 2_2
Vdac3
GDCA
GCDCA
Glycine-Trihydroxy BA (ISF)
OTU_22_Romboutsia_ilealis
Tmpo
Midazolam
OTU_253_Lachnospiraceae
Sdha
OTU_813_Romboutsia
Dld
Ctrc
OTU_278_uncultured_bacterium
Vdac2
related spectra of 'midazolam (delta 2.00)'
OTU_473_Romboutsia_ilealis
Stard10
OTU_344_uncultured_bacterium
related spectra of 'oxandrolone (delta -26...
OTU_830_Lachnospiraceae
Pnp
OTU_779_uncultured_bacterium
Cpne3
Succinate-Trihydroxy BA
OTU_775_uncultured_bacterium
Glod4
OTU_791_Blautia
Psmb6l1;Psmb6;Psmb6l1;Psmb6
Pafah1b1
OTU_919_uncultured_bacterium
Gdpd3;rCG_40036;rCG_40036;rCG_40036;rCG_40...
Eno1
Hnrnpu
TDCA
Rab2a
Octanoyl-Trihydroxy BA
HDCA
Msn
Pm20d1
Trihydroxy BA (delta 179.0803)
Trihydroxy BA (delta -3.9922)
TCDCA
-1.0 -0.5 0.0 0.5 1.0
Scaled weight

### Supplementary_Figure_S10.pdf

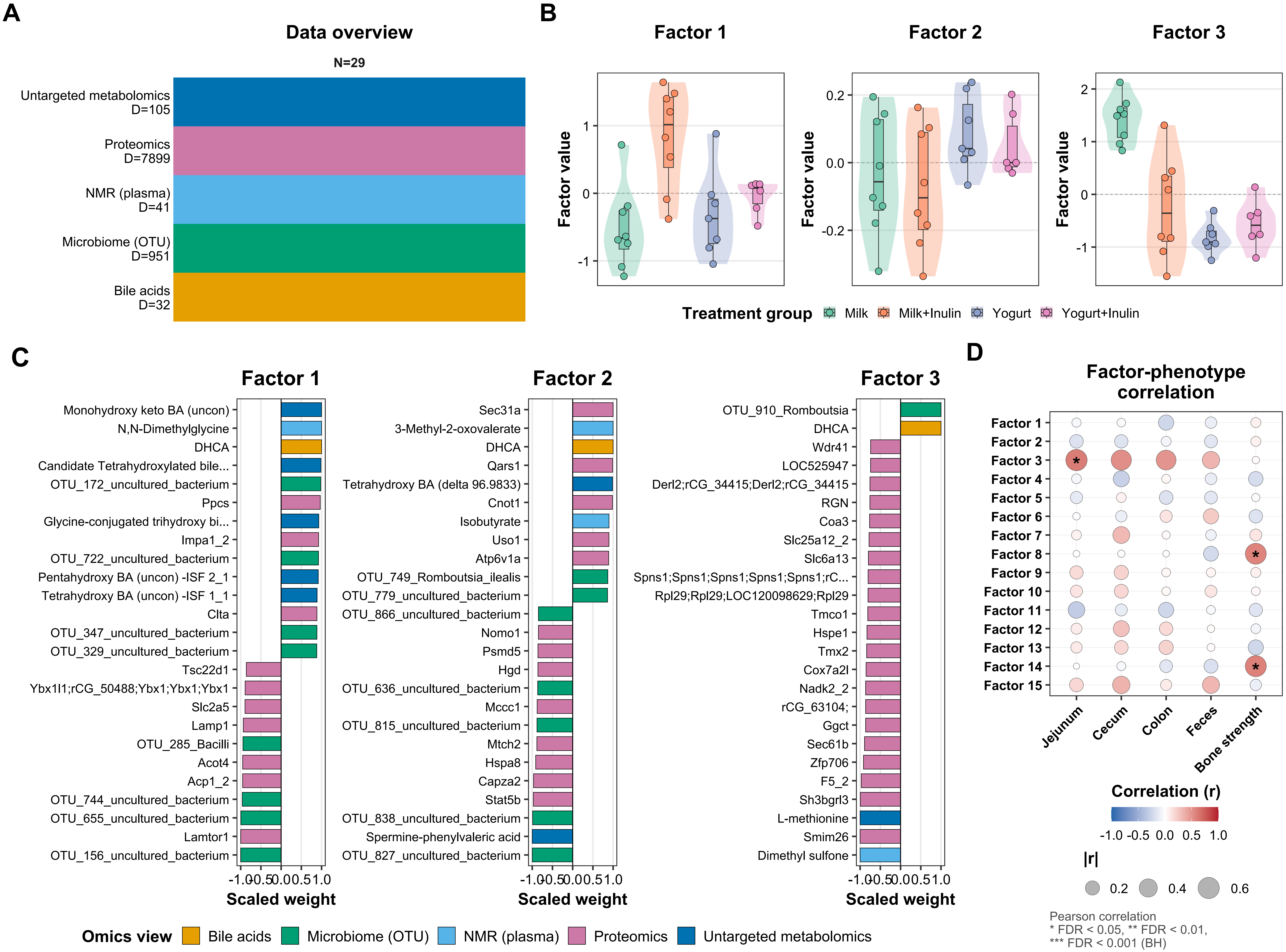

A
Data overview
N=29
Untargeted metabolomics D=105
Proteomics D=7899
NMR (plasma) D=41
Microbiome (OTU) D=951
Bile acids D=32
B
Factor 1
Factor value
1
0
-1
Factor 2
Factor value
0.2
0.0
-0.2
Factor 3
Factor value
2
1
0
-1
Treatment group
Milk
Milk+Inulin
Yogurt
Yogurt+Inulin
C
Factor 1
Monohydroxy keto BA (uncon)
N,N-Dimethylglycine
DHCA
Candidate Tetrahydroxylated bile...
OTU_172_uncultured_bacterium
Ppcs
Glycine-conjugated trihydroxy bi...
Impa1_2
OTU_722_uncultured_bacterium
Pentahydroxy BA (uncon) -ISF 2_1
Tetrahydroxy BA (uncon) -ISF 1_1
Clta
OTU_347_uncultured_bacterium
OTU_329_uncultured_bacterium
Tsc22d1
Ybx1l1;rCG_50488;Ybx1;Ybx1;Ybx1
Slc2a5
Lamp1
OTU_285_Bacilli
Acot4
Acp1_2
OTU_744_uncultured_bacterium
OTU_655_uncultured_bacterium
Lamtor1
OTU_156_uncultured_bacterium
-1.0 -0.5 0.0 0.5 1.0
Scaled weight
Factor 2
Sec31a
3-Methyl-2-oxovalerate
DHCA
Qars1
Tetrahydroxy BA (delta 96.9833)
Cnot1
Isobutyrate
Uso1
Atp6v1a
OTU_749_Romboutsia_ilealis
OTU_779_uncultured_bacterium
OTU_866_uncultured_bacterium
Nomo1
Psmd5
Hgd
OTU_636_uncultured_bacterium
Mccc1
OTU_815_uncultured_bacterium
Mtch2
Hspa8
Capza2
Stat5b
OTU_838_uncultured_bacterium
Spermine-phenylvaleric acid
OTU_827_uncultured_bacterium
-1.0 -0.5 0.0 0.5 1.0
Scaled weight
Factor 3
OTU_910_Romboutsia
DHCA
Wdr41
LOC525947
Derl2;rCG_34415;Derl2;rCG_34415
RGN
Coa3
Slc25a12_2
Slc6a13
Spns1;Spns1;Spns1;Spns1;Spns1;rC...
Rpl29;Rpl29;LOC120098629;Rpl29
Tmco1
Hspe1
Tmx2
Cox7a2l
Nadk2_2
rCG_63104;
Ggct
Sec61b
Zfp706
F5_2
Sh3bgrl3
L-methionine
Smim26
Dimethyl sulfone
-1.0 -0.5 0.0 0.5 1.0
Scaled weight
Omics view
Bile acids
Microbiome (OTU)
NMR (plasma)
Proteomics
Untargeted metabolomics
D
Factor-phenotype correlation
Factor 1
Factor 2
Factor 3
Factor 4
Factor 5
Factor 6
Factor 7
Factor 8
Factor 9
Factor 10
Factor 11
Factor 12
Factor 13
Factor 14
Factor 15
Jejunum
Cecum
Colon
Feces
Bone strength
*
*
*
Correlation (r)
-1.0 -0.5 0.0 0.5 1.0
|r|
0.2
0.4
0.6
Pearson correlation
* FDR < 0.05, ** FDR < 0.01,
*** FDR < 0.001 (BH)

### Supplementary_Figure_S11.pdf

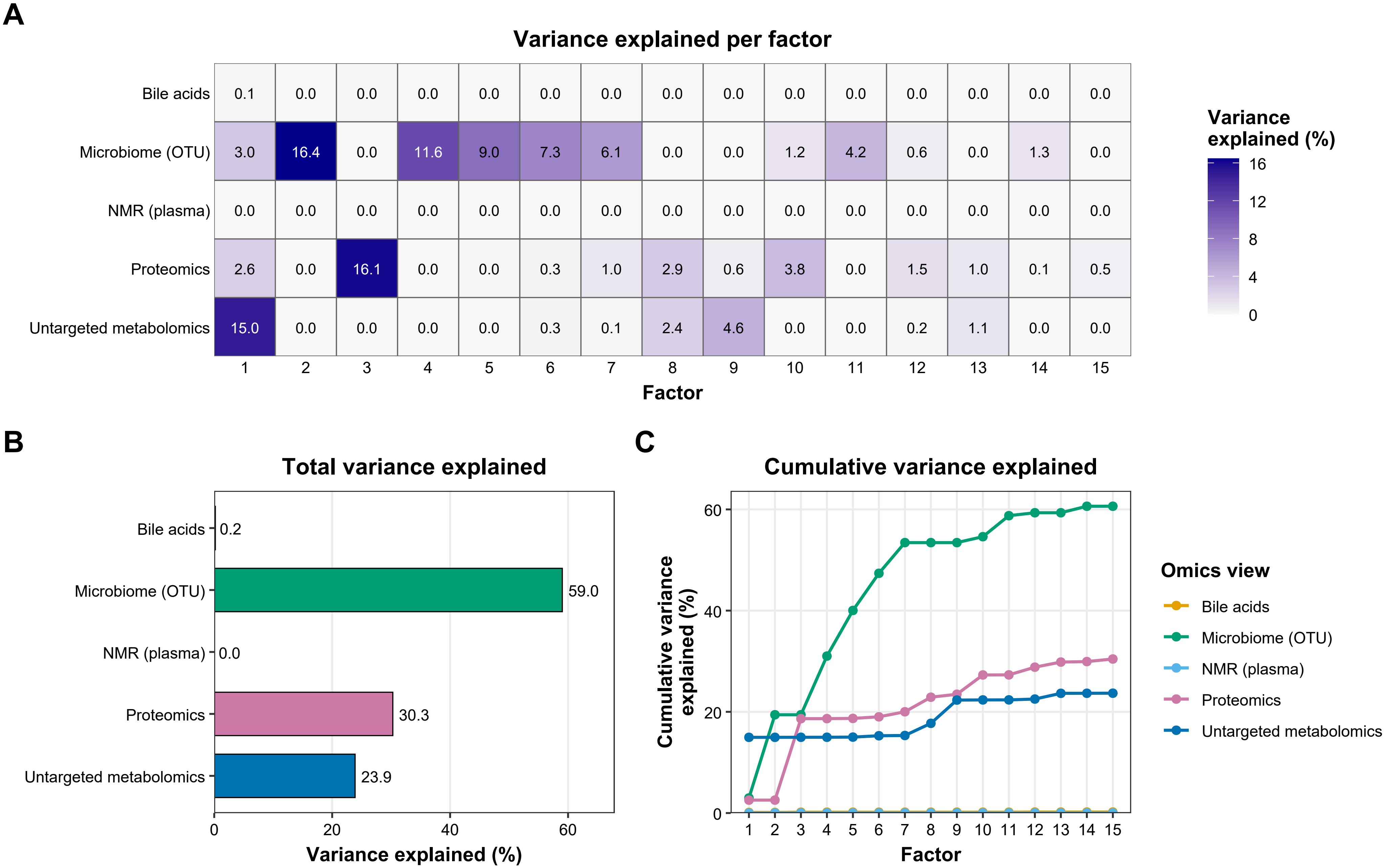

A
Variance explained per factor
Bile acids 0.1 0.0 0.0 0.0 0.0 0.0 0.0 0.0 0.0 0.0 0.0 0.0 0.0 0.0 0.0
Microbiome (OTU) 3.0 16.4 0.0 11.6 9.0 7.3 6.1 0.0 0.0 1.2 4.2 0.6 0.0 1.3 0.0
NMR (plasma) 0.0 0.0 0.0 0.0 0.0 0.0 0.0 0.0 0.0 0.0 0.0 0.0 0.0 0.0 0.0
Proteomics 2.6 0.0 16.1 0.0 0.0 0.3 1.0 2.9 0.6 3.8 0.0 1.5 1.0 0.1 0.5
Untargeted metabolomics 15.0 0.0 0.0 0.0 0.0 0.3 0.1 2.4 4.6 0.0 0.0 0.2 1.1 0.0 0.0
1 2 3 4 5 6 7 8 9 10 11 12 13 14 15
Factor
Variance explained (%)
16
12
8
4
0
B
Total variance explained
Bile acids 0.2
Microbiome (OTU) 59.0
NMR (plasma) 0.0
Proteomics 30.3
Untargeted metabolomics 23.9
0 20 40 60
Variance explained (%)
C
Cumulative variance explained
Cumulative variance explained (%)
60
40
20
0
1 2 3 4 5 6 7 8 9 10 11 12 13 14 15
Factor
Omics view
Bile acids
Microbiome (OTU)
NMR (plasma)
Proteomics
Untargeted metabolomics
